# The Case for Greed in Cryo-EM 2D Classification

**DOI:** 10.64898/2026.12.07.771140

**Authors:** David Silva-Sánchez, Roey Yadgar, Roy R. Lederman

## Abstract

Two-dimensional classification is the procedure of grouping and averaging noisy particle images in cryo-electron microscopy (cryo-EM) structure determination pipelines. Here we present HR2D, which extends Hartigan’s greedy local-search *k*-means clustering approach to a cryo-EM algorithm that jointly selects classes, in-plane rotations, and in-plane shifts while accounting for the contrast transfer function. The approach is motivated by recent results showing that Hartigan’s algorithm is more robust than Lloyd’s k-means in high-dimensional, high-noise settings; related expectation–maximization (EM) methods widely used in cryo-EM use a more advanced soft assignment strategy, but remain susceptible to the same failure mechanism as Lloyd’s algorithm. We implement HR2D using search strategies adapted from RELION. We demonstrate that HR2D achieves near-exact class recovery in synthetic datasets, outperforming most established software. On experimental datasets spanning preferred orientation and compositional and conformational heterogeneity, we demonstrate that HR2D is competitive with established software and more consistent across the datasets.

## Introduction

Cryo-electron microscopy (cryo-EM) is an experimental technique that enables the study of biomolecular structure in its native state.^1^ Unlike other structural biology techniques, such as X-ray crystallography, cryo-EM does not require crystallization of the biomolecule. Instead, the sample is flash-frozen at cryogenic temperatures and imaged with an electron microscope, allowing researchers to study larger and more flexible proteins. The resulting images of the vitrified sample, known as micrographs, are processed to locate the individual particles, which are then extracted into a stack of particle images. Each particle image is a noisy two-dimensional projection of the biomolecule taken from an unknown orientation. The stack is then processed to estimate the biomolecule’s three-dimensional electron density.

This work focuses on 2D classification, a step in the single-particle analysis pipeline that is available in most cryo-EM software packages. Its objective is to group particle images from similar projection directions and, in heterogeneous datasets, from similar conformations, so averaging within each class recovers views of the biomolecule at a higher signal-to-noise ratio than individual particle images. These class averages are typically used as templates to refine the particle picking procedure,^2–4^ or to identify key conformations and views of the biomolecule under study. 2D classification remains a standard component of analysis pipelines, including the end-to-end automated pipeline recently introduced by cryoSPARC.^5^

Traditional 2D classification methods, such as those in SPIDER^6^ and SPARX^7^ (the latter continued as SPHIRE^8^), assign each particle image to a single class and determine a single alignment (rotation and shift from center) for each image. This formulation is closely related to the classic *k*-means clustering problem,^9^ which it extends by considering rotations, shifts, and the contrast transfer function (CTF). Indeed, the traditional algorithms resemble Lloyd’s algorithm,^10^ commonly known as *the k*-means algorithm, which alternates between computing the average of each class and reassigning each sample to the class with the closest average. 2D classification software modified the *k*-means algorithm in several ways, most importantly by adding searches over possible particle image rotations and shifts. Another variation relevant to our discussion is reference-free alignment implemented in SPIDER, which estimates alignments with a correction that removes each image’s contribution from the global average before realigning it to the average of the remaining particle images;^11^ this is one component of Hartigan’s approach in this paper. Interestingly, this correction is absent from more modern software that uses different algorithms. Among more recent variations of the traditional algorithms is the Iterative Stable Alignment and Clustering (ISAC) method,^12, 13^ which introduces EQK-means, a variation of *k*-means in which all classes are constrained to have the same size. Similarly, ACK-means^14^ adds an adaptive constraint on class sizes to the *k*-means loss, which favors similarly populated classes instead of fixing their sizes.

Widely used software packages, such as RELION,^15^ cisTEM,^16^ and cryoSPARC,^17^ formulate 2D classification as a statistical inference problem and use the expectation maximization (EM) algorithm^18^ to estimate the model parameters. EM replaces *k*-means’s “hard assignment” of a single class and a single rotation and shift to each particle image with “soft assignment” based on how likely it is that the particle image came from each class and each rotation and shift. The soft assignment and other details of the algorithm tend to make it more robust for 2D classification. Other modern packages adopt different approaches; EMAN2^19^ and Aspire^20^ use representations and metrics that make comparisons between particle images invariant to rotation and shift, allowing classification without alignment. More recently, AlignPCA2D^21^ was introduced as a new method for Xmipp,^22^ using principal component analysis to represent the data in a lower-dimensional space before classifying it with Lloyd’s *k*-means algorithm.^10^

It has recently been shown that Lloyd’s algorithm performs poorly in the high-dimensional, high-noise regime,^23^ which is the regime of cryo-EM image processing, and that a lesser-known greedy alternative, Hartigan’s *k*-means algorithm,^24^ performs considerably better in this regime. Although modern cryo-EM software packages use more sophisticated EM algorithms, these are susceptible to problems similar to those of Lloyd’s algorithm in this regime. In this paper, we introduce HR2D, a greedy algorithm that applies Hartigan’s ideas to the 2D classification problem in cryo-EM. Hartigan’s algorithm visits one sample at a time and asks, “Can I reassign this sample to a different class to reduce the overall loss?” This question turns out to be subtly different from the reassignment to the nearest class by the *k*-means algorithm. Interestingly, Hartigan’s original algorithm has already been used in SPIDER,^6^ but there it was used as-is for raw *k*-means clustering after aligning all particle images to a common frame of reference (which is difficult to define); the frame of reference is then re-estimated through reference-free alignment,^11^ and the procedure is repeated. In this paper, we formulate Hartigan updates directly for cryo-EM, selecting classes and alignments jointly without first aligning all particle images to a common frame.

Although Hartigan’s algorithm looks similar to Lloyd’s *k*-means algorithm and behaves similarly in some regimes, the two differ sharply in the high-dimensional, high-noise regime.^23^ We show that this difference persists in cryo-EM by comparing our algorithm with an implementation based on Lloyd’s algorithm that shares the same infrastructure. We note that HR2D reverts to the more traditional hard assignment approach, forgoing the advantages of soft assignments, yet it remains competitive with modern methods. A soft-assignment approach combining the strengths of both approaches is in preparation. We also expect the principles to extend to 3D classification and refinement.

The main contributions of this paper are 1) a greedy approach to 2D classification in cryo-EM based on Hartigan’s *k*-means algorithm, derived from first principles, which treats the selection of classes, rotations, and shifts in a unified way and accounts for the CTF directly; 2) a practical implementation of this approach, based on ideas from RELION; and 3) a demonstration that the resulting algorithm performs consistently well across datasets with different sources of difficulty.

## Results

### 2D classification with hard assignments

In this paper, we use a “hard assignment” 2D classification objective, which aims to cluster particle images into *K* disjoint classes that minimize the within-class variance, while accounting for the in-plane rotations and shifts of the particle images and for their blurring by the CTF,

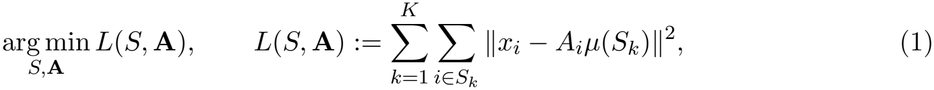

where 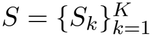 is a partition of the particle images, with *S*_*k*_ = {*i* : *z*_*i*_ = *k*}, and 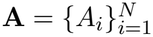 is a set of imaging operators *A*_*i*_ = *C*_*i*_*T*_*i*_*R*_*i*_, one per image, each accounting for its CTF (*C*_*i*_), in-plane shift (*T*_*i*_) and in-plane rotation (*R*_*i*_); *C*_*i*_ is assumed to be known, whereas *T*_*i*_ and *R*_*i*_ are parameters in the optimization. With a slight abuse of terminology, we refer to *L*(*S*, **A**) as the “*k*-means loss” throughout the paper, although, unlike the classic *k*-means loss, it accounts for the imaging operators *A*_*i*_; this is meant to distinguish the “hard assignment” *k*-means-style loss from the “soft assignment” log-likelihood loss that is used in EM and other methods.

For a given partition *S* and set of imaging operators **A**, the average of class *k* is obtained by solving

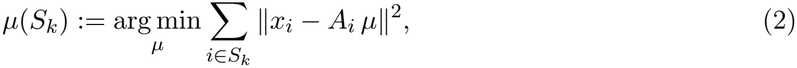

whose solution satisfies the normal equations

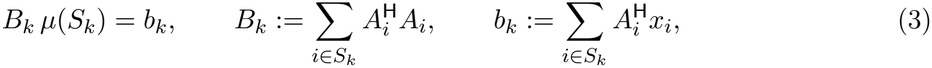

where *A*^H^ denotes the Hermitian transpose.

### A 2D classification version of Hartigan’s *k*-means algorithm

Given the recently characterized advantages of Hartigan’s algorithm over Lloyd’s classic *k*-means algorithm, we introduce a Hartigan-like algorithm for the hard-assignment 2D classification problem defined in equation (1). Like Hartigan’s algorithm, the new algorithm, which we refer to as HR2D, is a greedy algorithm that updates the parameters (class, rotation, and shift) of a single particle image at each step to optimize the loss defined in equation (1). Supplementary Note 1 describes Lloyd’s and Hartigan’s algorithms for the *k*-means problem, and Supplementary Algorithms 1 and 2 provide their pseudocode.

As a starting point, suppose we have a new particle image *x*_*j*_ that is not assigned to any class, and a partition *S* = {*S*_1_, …, *S*_*K*_} of the remaining particle images (so that *j* ∉ *S*_*k*_ for every *k*). We denote by 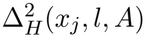 the change in the minimized total loss caused by adding the image *x*_*j*_ to class *l* with imaging operator *A*, which combines its rotation, shift, and CTF, compared to the overall loss before *x*_*j*_ was introduced. Conveniently, 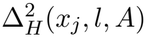, which we call *Hartigan’s Score*, satisfies the following equation

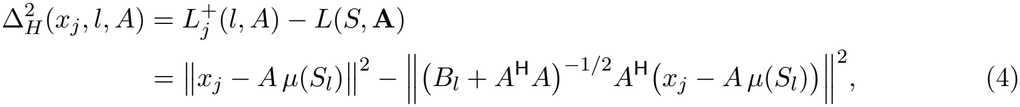

where 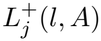 is the *k*-means loss after inserting image *x*_*j*_ into class *S*_*l*_ with imaging operator *A*, and *L*(*S*, **A**) is the loss before insertion. A derivation of Hartigan’s Score is provided in Supplementary Note 2. In an HR2D update, since the image is already assigned to a class and alignment, its contribution is removed from its current class before candidate classes and alignments are scored; the lowest-scoring candidate is selected. Conveniently, the class averages *µ*(*S*_*l*_) do not need to be recomputed “from scratch” (see Implementation details in Methods). However, explicitly computing ^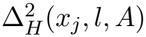^ for every possible rotation and shift (*A*) is computationally expensive; therefore, we adopt RELION’s hierarchical search strategy as an efficient approximation to the full search.

The fully online formulation of HR2D requires computing Hartigan’s Score (equation (4)) for each particle image and deciding whether to reassign it before continuing to the next one. In contrast, expectation–maximization and Lloyd’s *k*-means process all particle images simultaneously, which makes them well suited to computation on GPUs. The practical implementation of HR2D therefore computes Hartigan’s Score and assignments of a small subset (minibatch) of particle images simultaneously (see Minibatching strategy in Methods). While this implementation does not enjoy the theoretical properties of Hartigan’s algorithm, minibatches based on Hartigan’s classification criterion have been demonstrated to work well in practice (A. Pfeffer, D.S.S., Z. Chen, and R.R.L., *Hogwild Hartigan k-means Clustering*, in preparation). Figure 1 shows a schematic representation of the implementation, and Supplementary Algorithm 3 provides pseudocode for HR2D.

**Figure 1:**
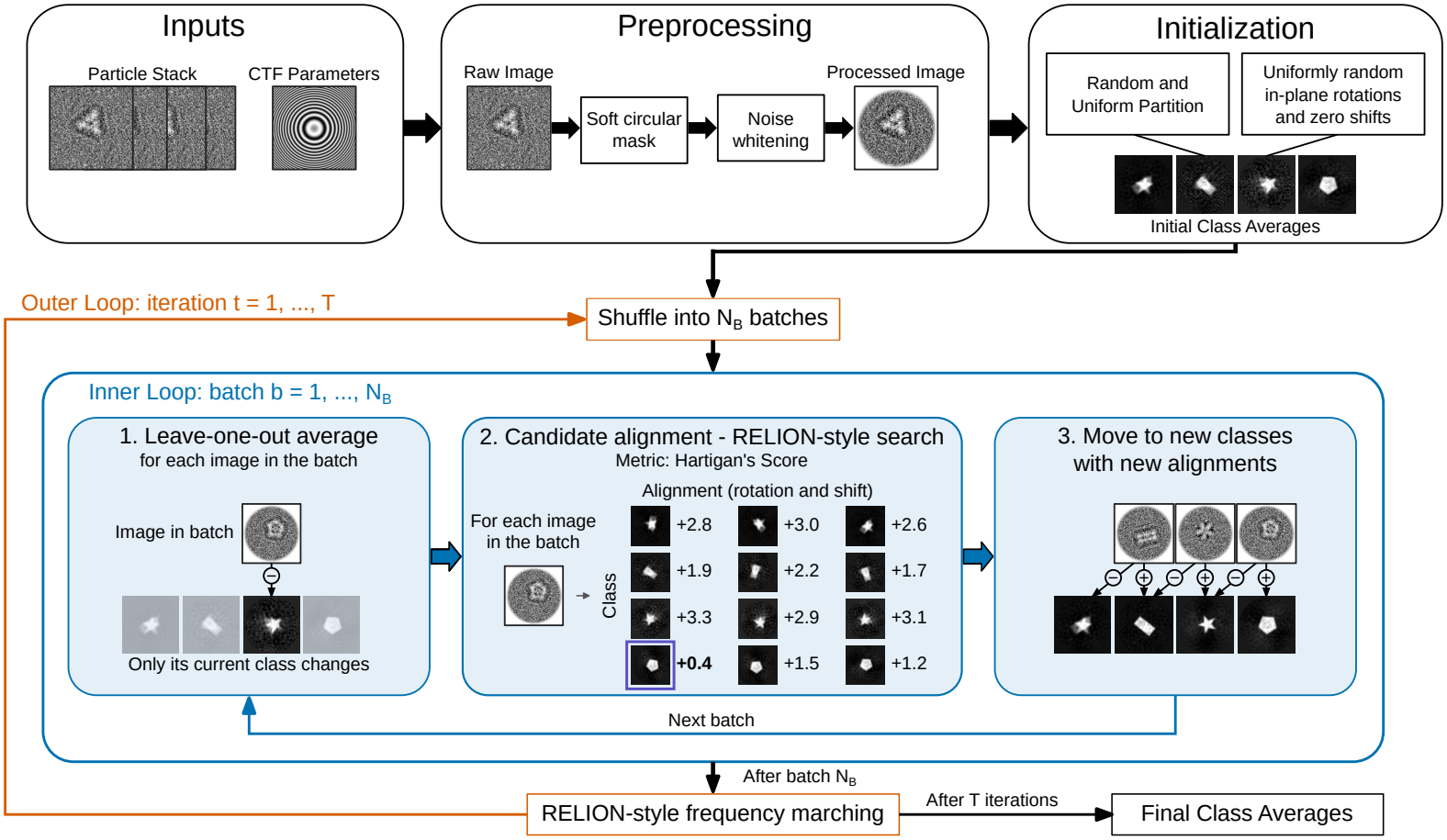
Implementation of Hartigan 2D Classification (HR2D). **Inputs:** particle images and their CTF parameters. **Preprocessing:** mask and whiten the images. **Initialization:** random partition into *K* classes, with random in-plane rotations and zero shifts. **Outer loop** (orange): at each iteration, shuffle the images into *N*_*B*_ batches. **Inner loop** (blue): for each batch, (1) compute, for each image, the average of its current class without it; (2) score every candidate class and alignment from a RELION-style search with Hartigan’s Score (equation (4)) and select the lowest; (3) remove the images from their old classes, with their old alignments, and add them to their new classes, with their new alignments, updating the class averages. After each iteration, the resolution increases through RELION-style frequency marching. The scores shown are schematic (Methods).

For comparison, we also implement a 2D classification method based on Lloyd’s *k*-means algorithm (Supplementary Note 1), which we refer to as HR2D-Lloyd (Methods). HR2D-Lloyd uses the same infrastructure as HR2D, including the same computation of the class averages (equation (2)) and the same search over rotations and shifts. Unlike HR2D, it selects both the class and the alignment of each image by Euclidean distance to the class averages, rather than by the increase in the *k*-means loss. As in Lloyd’s *k*-means algorithm, HR2D-Lloyd alternates between reassigning all particle images and updating the class averages. Supplementary Algorithm 4 provides pseudocode for HR2D-Lloyd.

In the following, we compare HR2D with HR2D-Lloyd and widely used 2D classification software on simulated and experimental datasets with different sources of difficulty. On simulated data, HR2D is the least sensitive to initialization among the methods compared, and consistently recovers the ground-truth classes. On experimental data, HR2D performs well across all datasets, whereas each established method struggles with at least one dataset.

### Benchmarks on simulated data

We first benchmark Hartigan’s approach on two simulated datasets: (i) four geometric shapes, namely a triangle, a rectangle, a five-pointed star, and a pentagon; and (ii) ten views of heat shock protein 90 (hsp90). For each dataset, we simulate 200 × *K* particle images (*K* = 4 for the geometric shapes and *K* = 10 for hsp90) at a signal-to-noise ratio (SNR) of 0.01, each with a random CTF, in-plane rotation, and in-plane shift (see Methods).

For each dataset, we run HR2D, HR2D-Lloyd, RELION’s EM and VDAM algorithms, cryoSPARC, and Xmipp’s AlignPCA2D, each with 100 random seeds. HR2D and HR2D-Lloyd share the same initialization for each seed. We evaluate each run with two metrics: 1) the normalized mutual information (NMI) between the estimated partition and the ground-truth partition, and 2) the loss defined in equation (1). For interpretability, we report the loss per particle and the excess over the loss of the ground-truth partition, rotations, and shifts (see Methods). Unlike the NMI, evaluating this loss across initializations shows variability in both the assignments and the estimated rotations and shifts. However, we note that this metric is not the optimization objective for methods other than HR2D and HR2D-Lloyd. When computing the k-means loss for the other methods, we compute equation (1) using their predicted assignments, in-plane rotations, and in-plane shifts, including recomputing the class averages.

Figure 2a,b shows an example image from each dataset and the ground-truth class averages. Figure 2c–f shows, for each method and initialization, the NMI with respect to the ground-truth partition (c, d) and the excess *k*-means loss (e, f). On the geometric dataset, RELION-VDAM recovers the true partition in 98 of 100 runs using an NMI ≥ 0.99 as the recovery criterion, followed by HR2D with 96, compared with 70 for HR2D-Lloyd. Although all methods recover, on average, a partition close to the ground truth, RELION-EM shows the most variance across initializations, recovering the true partition in only 53 runs.

**Figure 2:**
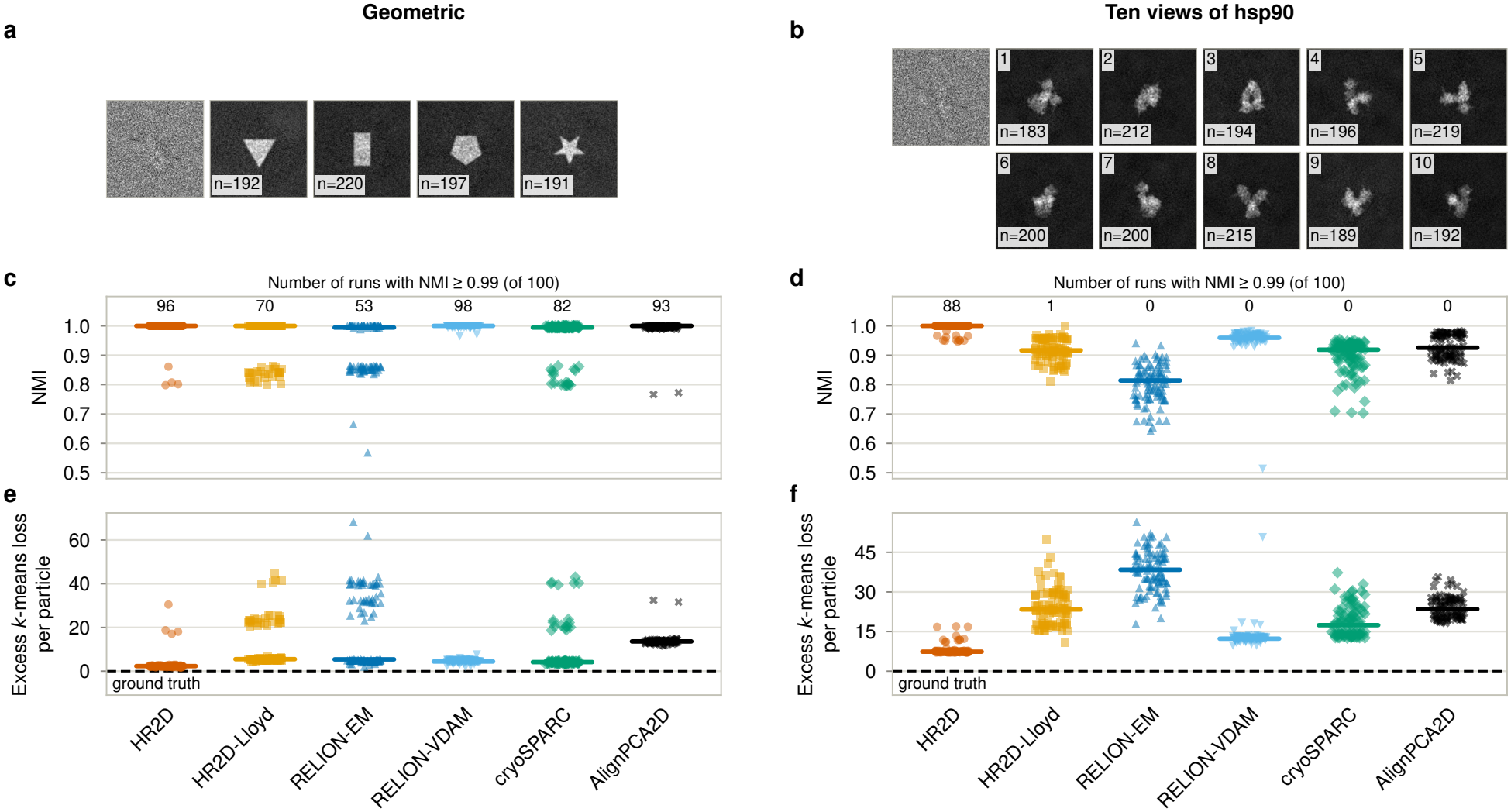
2D classification of two simulated datasets over 100 initializations. **(a**,**b)** An example particle image and the ground-truth class averages of the geometric shapes (**a**) and the ten views of hsp90 (**b**) datasets. We obtain the class averages by averaging particle images under their true assignments, rotations, and shifts, and we label each with the number of images generated for that class. **(c**,**d)** Normalized mutual information (NMI) between the estimated and ground-truth partitions for each of the 100 runs of each method on the geometric shapes (**c**) and hsp90 (**d**) datasets. The numbers above each method give the number of runs that achieve an NMI of at least 0.99 with the ground-truth partition. **(e**,**f)** Excess *k*-means loss per particle of each run, as the difference from the loss of the ground-truth assignments and alignments, on the geometric shapes (**e**) and hsp90 (**f** ) datasets (Methods). The dashed line marks the ground-truth loss. We evaluate the *k*-means loss as described in the Methods. In **c–f**, each marker represents a single run, and horizontal bars mark the medians.

On the ten views of hsp90, the differences between methods are larger (Fig. 2d,f). HR2D recovers the true partition in 88 of the 100 runs, and HR2D-Lloyd in 1. None of the other methods recover it in any of the 100 runs. RELION-VDAM comes closest, with NMI values concentrated just below 1 (median 0.96), while RELION-EM, cryoSPARC, and AlignPCA2D spread over a wider range of NMI values. Except for HR2D and RELION-VDAM, all methods show substantial variance in both the NMI and the *k*-means loss.

The *k*-means loss shows the same behavior as the NMI (Fig. 2e,f). Since the loss depends on both the assignments and the estimated rotations and shifts, this indicates that the differences between methods extend to the estimated alignments. HR2D attains the lowest median loss on both datasets, with RELION-VDAM close behind on the geometric shapes, and its loss also varies the least across initializations. On the geometric shapes, the few HR2D runs with higher loss are those that do not recover the true partition.

### Benchmarks on experimental data

We next apply HR2D to four experimental datasets that pose different challenges for 2D classification. We start with a well-behaved baseline, the 80S ribosome (EMPIAR-10028), followed by the hemagglutinin trimer (EMPIAR-10096) dataset with preferred orientation, the 50S ribosomal subunit assembly intermediates (EMPIAR-10076) with compositional heterogeneity, and the pre-catalytic spliceosome (EMPIAR-10180) with continuous conformational heterogeneity. All particle images are downsampled to 128 × 128 pixels.

We compare HR2D with HR2D-Lloyd, RELION-EM, RELION-VDAM, cryoSPARC, and AlignPCA2D, all run with *K* = 50 classes and their default parameters. We set the particle diameter separately for each dataset. This determines the coarse-search resolution in RELION-EM, RELION-VDAM, HR2D, and HR2D-Lloyd, and defines the mask for RELION-EM and RELION-VDAM. We also set the resolution limits in cryoSPARC and AlignPCA2D as described in the Methods. Supplementary Table S2 reports these values for each dataset, together with the number of particles and the box and pixel sizes. In all cases, we run HR2D with minibatches of 128 particle images (see Methods).

We evaluate the results by visually inspecting the class averages and by the *k*-means loss computed with the assignments, rotations, and shifts returned by each method. When comparing the class averages visually, we show the original class averages produced by each method. For the loss, we instead recompute them from our preprocessed images under those assignments, rotations, and shifts (see Methods), since each method computes its class averages differently and this could incur spurious differences in the loss. We report the loss defined in equation (1), divided by the number of particle images, as the excess over the lowest final loss among all methods. RELION-VDAM, cryoSPARC (under default parameters), and AlignPCA2D process subsets of the particle images in their early iterations, so assignments, rotations, and shifts for all images are available only in their final result. For these methods, we therefore report only the final loss.

### 80S ribosome (EMPIAR-10028)

As a baseline, we use the *Plasmodium falciparum* 80S ribosome dataset (EMPIAR-10028),^25^ consisting of 105 247 particles, which provide high-contrast images of the ribosome, most of which are relatively well centered. Figure 3a shows the ten most populated classes of the 50 classes obtained by each method; all classes are shown in Supplementary Fig. S1.

**Figure 3:**
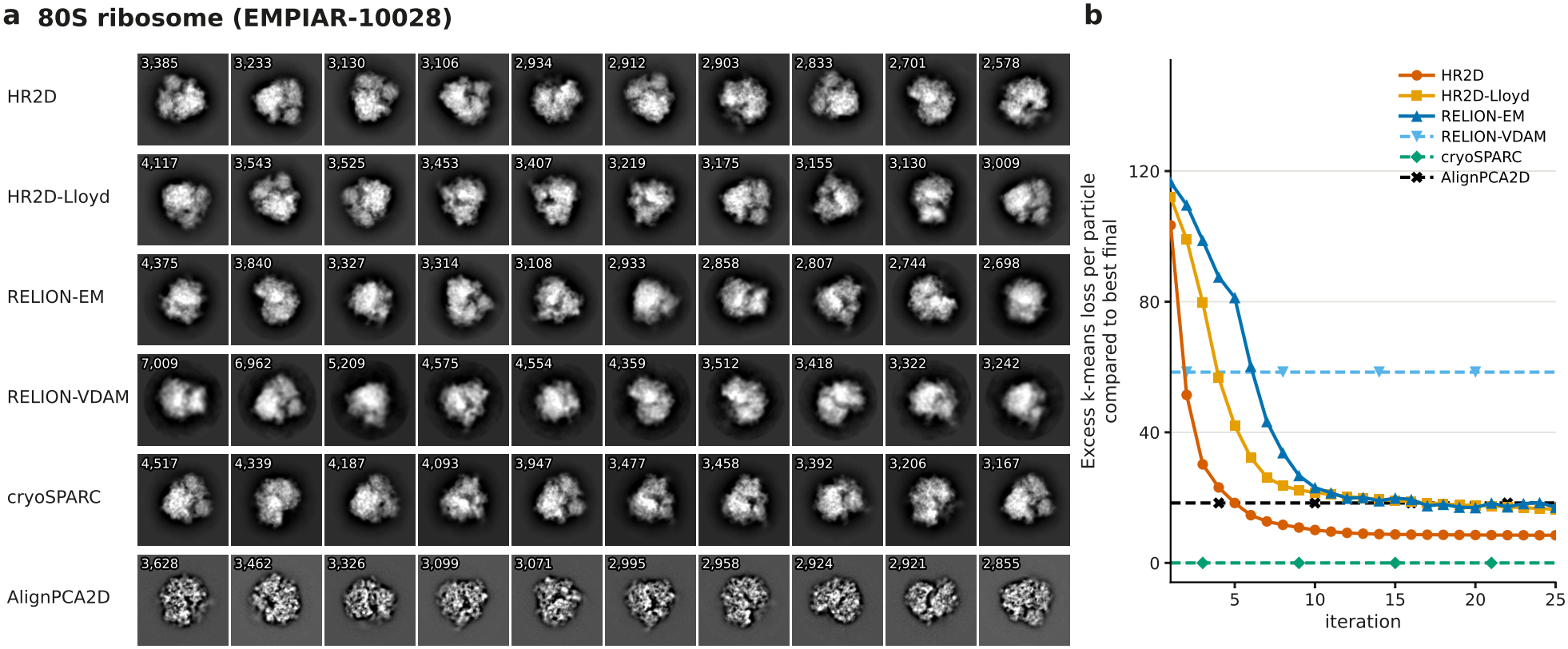
2D classification of the *P. falciparum* 80S ribosome dataset (EMPIAR-10028). **(a)** The ten most populated of the *K* = 50 classes obtained by each method, as produced by the method itself. Classes are ordered by population. The number of particles assigned to each class is shown in the top-left corner of its average. **(b)** Excess *k*-means loss per particle over the iterations, relative to the lowest final loss among all methods (Methods). Solid lines show the loss at each iteration for HR2D, HR2D-Lloyd, and RELION-EM. Dashed lines show the final loss for RELION-VDAM, cryoSPARC, and AlignPCA2D. For all methods, we use their returned assignments, rotations, and shifts to compute the k-means loss (equation (1)), as described in the Methods.

Figure 3b shows the loss (equation (1)) for each method. The lowest loss is attained by cryoSPARC, followed by HR2D, while HR2D-Lloyd, RELION-EM, and AlignPCA2D converge to solutions with similar, slightly higher loss values, and RELION-VDAM to a considerably higher one. This is reflected in the class averages, since all methods except RELION-VDAM recover well-defined class averages with clear high-resolution features. HR2D also converges in fewer iterations than HR2D-Lloyd and RELION-EM. Supplementary Figure S2 shows the NMI between the partitions obtained by every pair of methods. Most methods partition the data similarly, with NMI values between 0.72 and 0.77, while RELION-VDAM is again an outlier, with an NMI of around 0.5 with every other method. On this dataset, most methods therefore reach similar results.

### Untilted influenza hemagglutinin trimer (EMPIAR-10096)

We next consider a dataset of the influenza hemagglutinin trimer (EMPIAR-10096),^26^ a system known to adopt a strongly preferred orientation, so that most particles show top views, that is, views down the long axis of the trimer. We use the untilted picked particles deposited in EMPIAR. Figure 4a shows, for each method, ten of its 50 class averages, selected to illustrate different viewing directions; all classes are shown in Supplementary Fig. S3.

**Figure 4:**
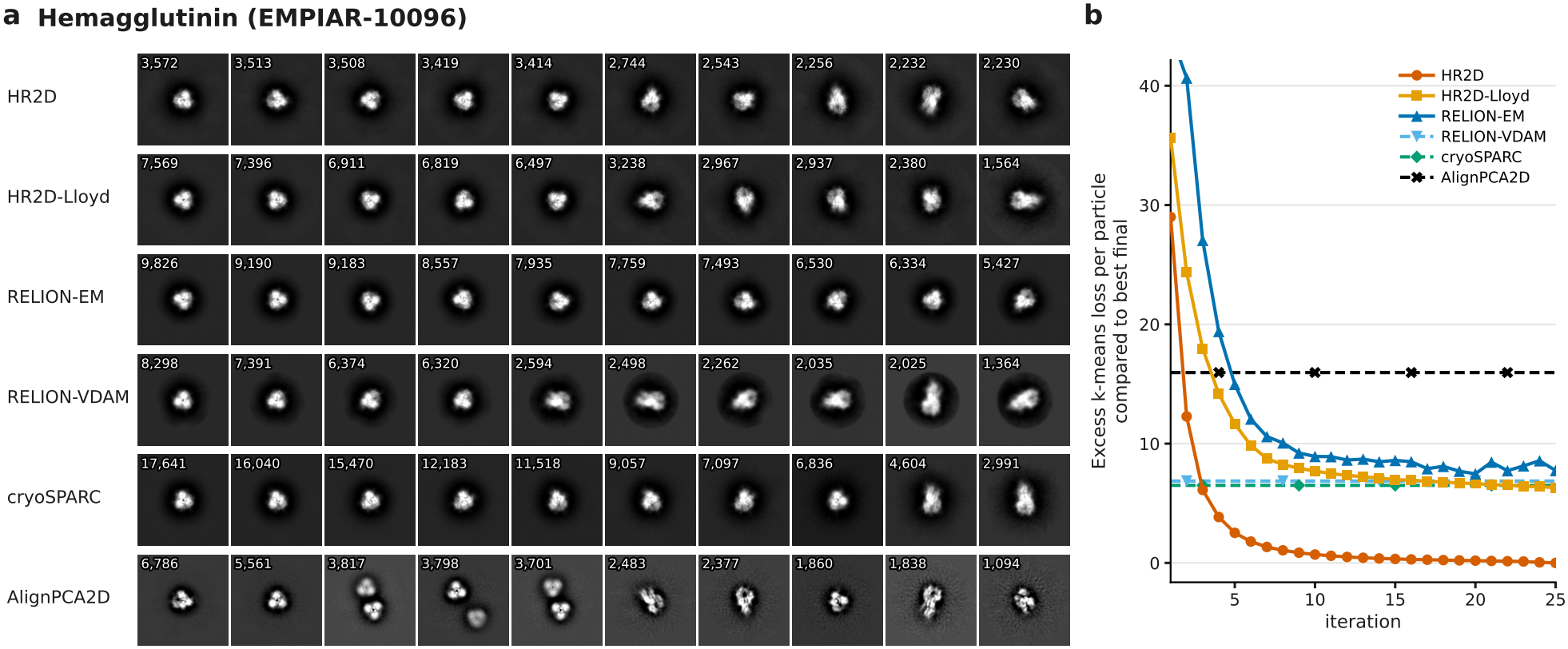
2D classification of the influenza hemagglutinin trimer dataset (EMPIAR-10096). **(a)** A selection of ten of the *K* = 50 classes obtained by each method, chosen by visual inspection to show classes from different viewing directions, with the number of particles assigned to each class shown in the top-left corner. We show the class averages produced by each method. Supplementary Figure S3 shows all classes. **(b)** Excess *k*-means loss per particle over the iterations, relative to the lowest final loss among all methods. Solid lines show the loss at each iteration for HR2D, HR2D-Lloyd, and RELION-EM. Dashed lines show the final loss for RELION-VDAM, cryoSPARC, and AlignPCA2D. For all methods, we use their returned assignments, rotations, and shifts to compute the k-means loss (equation (1)), as described in the Methods.

In addition to its preferred orientation, this dataset contains many picked particle images in which more than one particle appears. As a result, class averages can contain signal from several particles, which makes it important for 2D classification to separate these particle images into junk classes, especially for downstream steps such as consensus reconstruction. On this dataset, most methods behave similarly, with a good balance between classes covering the viewing directions present in the dataset and junk classes. AlignPCA2D is the exception: most of its classes contain multiple particles, and particles in junk classes account for 76% of the dataset. Here, we consider a class to be junk when, by visual inspection, its average contains more than one particle, or when no particle can be identified due to noise or numerical artifacts. Figure 4b shows the excess *k*-means loss per particle over the iterations. HR2D attains the lowest value, while HR2D-Lloyd, RELION-EM, RELION-VDAM, and cryoSPARC converge to partitions and alignments with similar, slightly higher losses, and AlignPCA2D to a considerably higher one.

### 50S assembly intermediates (EMPIAR-10076)

The study of heterogeneity has become a central topic in cryo-EM, with recent benchmarks and community challenges dedicated to comparing the methods that address it.^27–29^ The performance of these methods depends on the quality of the particle stack used for analysis, so earlier stages of the analysis pipeline, such as 2D classification, must be effective in the presence of heterogeneity. We study two types of heterogeneity: compositional heterogeneity in this section and continuous conformational heterogeneity in the next. Here, we consider a dataset of bL17-depleted 50S ribosomal subunit assembly intermediates (EMPIAR-10076),^30^ which has a known high degree of compositional heterogeneity.

Figure 5a shows the ten most populated classes out of the 50 classes obtained by each method; all classes are shown in Supplementary Fig. S4. The class averages from all methods combine regions with high-resolution features and blurred regions, which likely correspond to variable parts of the complex. The location of these blurred regions is consistent across methods. The most populated classes of HR2D, HR2D-Lloyd, RELION-EM, and cryoSPARC mostly show clear ribosome features, while several of the most populated classes of AlignPCA2D and RELION-VDAM are blurry and show no clear ribosome features. In terms of the loss (Fig. 5b), cryoSPARC attains the lowest loss, followed closely by HR2D. HR2D’s loss decreases rapidly in the initial iterations, whereas the losses of HR2D-Lloyd and RELION-EM decrease more slowly.

**Figure 5:**
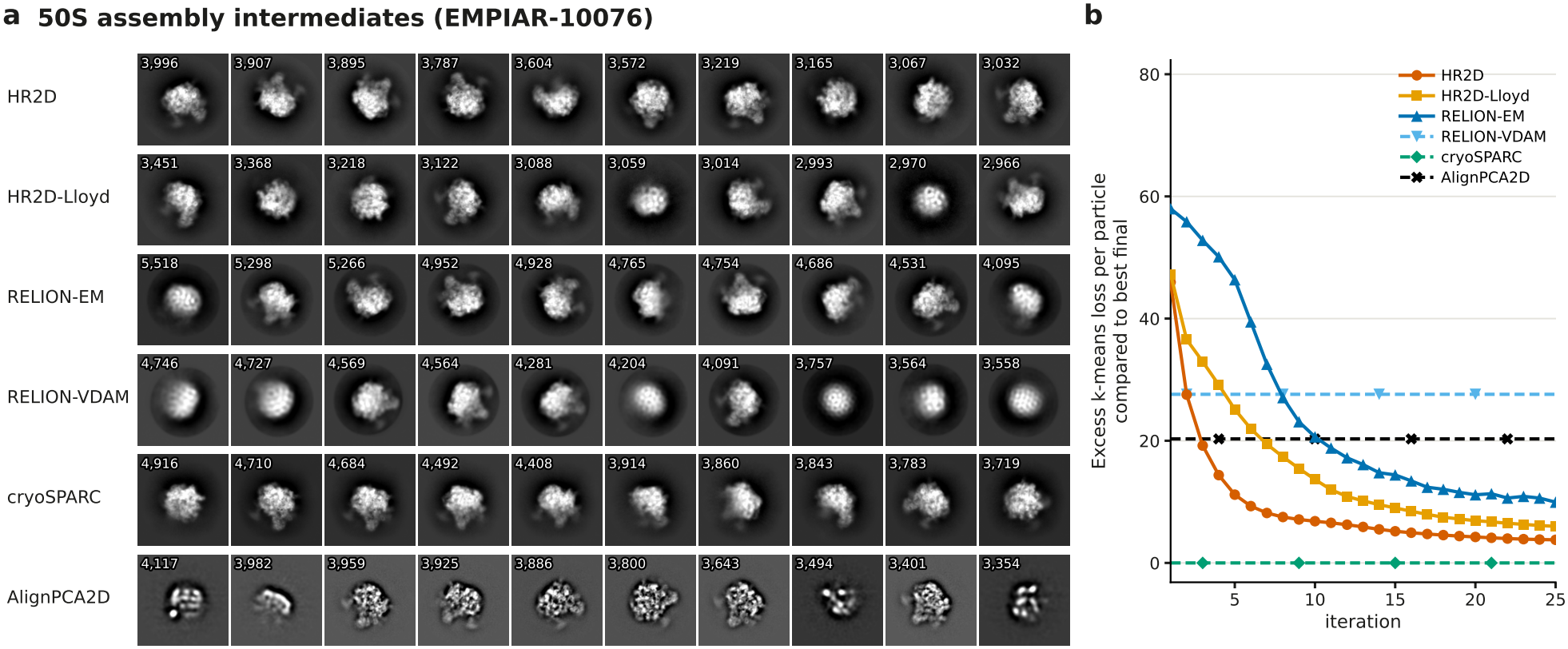
2D classification of the bL17-depleted 50S ribosomal subunit assembly intermediates dataset (EMPIAR-10076). **(a)** The ten most populated of the *K* = 50 classes obtained by each method, as produced by the method itself. Classes are ordered by population. The number of particles assigned to each class is shown in the top-left corner of its average. **(b)** Excess *k*-means loss per particle over the iterations, relative to the lowest final loss among all methods. Solid lines show the loss at each iteration for HR2D, HR2D-Lloyd, and RELION-EM. Dashed lines show the final loss for RELION-VDAM, cryoSPARC, and AlignPCA2D. For all methods, we use their returned assignments, rotations, and shifts to compute the k-means loss (equation (1)), as described in the Methods.

### Pre-catalytic spliceosome (EMPIAR-10180)

Finally, we consider a dataset of the pre-catalytic spliceosome (EMPIAR-10180),^31^ which has a high degree of continuous conformational heterogeneity. Figure 6a shows the ten most populated classes of the 50 classes obtained by each method, and Supplementary Fig. S5 shows all classes. As in the 50S assembly dataset, the class averages let us identify regions of high variance as blurred areas in otherwise high-resolution class averages.

**Figure 6:**
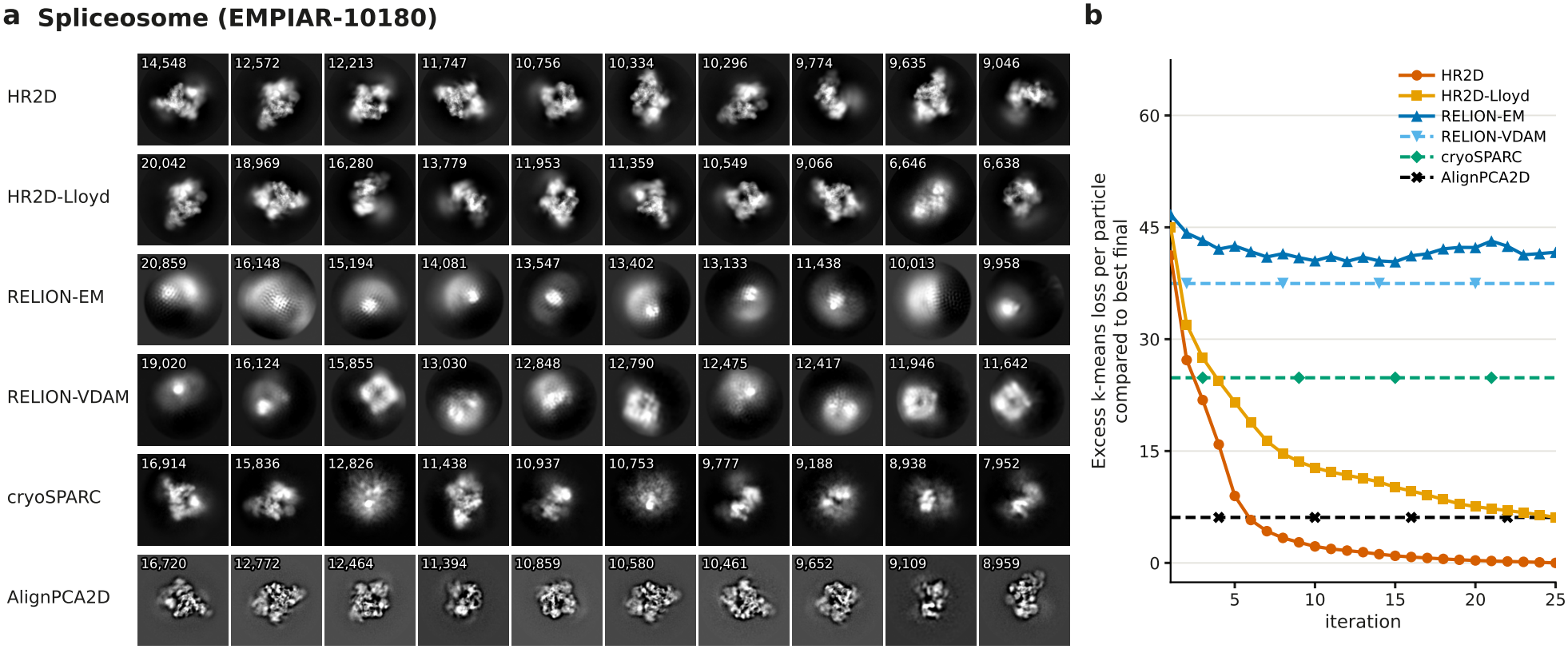
2D classification of the pre-catalytic spliceosome dataset (EMPIAR-10180). **(a)** The ten most populated of the *K* = 50 classes obtained by each method, as produced by the method itself. Classes are ordered by population. The number of particles assigned to each class is shown in the top-left corner of its average. **(b)** Excess *k*-means loss per particle over the iterations, relative to the lowest final loss among all methods. Solid lines show the loss at each iteration for HR2D, HR2D-Lloyd, and RELION-EM. Dashed lines show the final loss for RELION-VDAM, cryoSPARC, and AlignPCA2D. For all methods, we use their returned assignments, rotations, and shifts to compute the k-means loss (equation (1)), as described in the Methods.

On this dataset, HR2D and HR2D-Lloyd behave similarly, both recovering high-resolution class averages, while RELION-EM and RELION-VDAM fail to recover class averages that clearly represent the spliceosome. cryoSPARC recovers class averages of the complex, although at considerably lower resolution, and some of its most populated classes contain junk. AlignPCA2D follows HR2D and HR2D-Lloyd, also obtaining high-resolution class averages in which high-variance regions can be identified. The *k*-means loss broadly reflects these observations (Fig. 6b). HR2D attains the lowest value, followed by AlignPCA2D and HR2D-Lloyd, whose loss reaches a similar value after 25 iterations and is still decreasing, while cryoSPARC, RELION-VDAM, and RELION-EM reach considerably higher values. RELION-EM’s loss remains approximately constant across iterations, consistent with its failure on this dataset. RELION-EM, RELION-VDAM, and cryoSPARC may perform better with more careful parameter selection for this dataset.

## Discussion

We present a greedy algorithm for 2D classification in cryo-EM. The algorithm extends Hartigan’s *k*-means algorithm to the more complicated settings of 2D classification, accounting for rotations, shifts, and CTF. Unlike the traditional *k*-means-like approach and the more modern EM approach, the Hartigan-inspired algorithm iterates over individual particle images (not all images together) and reassigns them to clusters, rotations, and shifts that minimize the overall loss (crucially, not to the nearest average, or a soft assignment version thereof). We show that, as in Hartigan’s original algorithm, there is an efficient way to compute this assignment without recomputing the loss from scratch for each possible assignment.

Our practical implementation processes small batches of images, deviating from the fully online algorithm, and uses RELION’s search strategies.

We compared HR2D with established methods: RELION-EM, RELION-VDAM, cryoSPARC, and AlignPCA2D. In addition, we included a Lloyd-style version of HR2D to examine the importance of Hartigan’s approach compared to Lloyd’s approach, all other things being equal. The experiments on simulated data show that HR2D is stable across initializations on both datasets. HR2D performed well across all real-data experiments; in some cases it was the best-performing algorithm, and unlike other algorithms, it did not fail on any of the datasets we tested. We note, however, that in the absence of ground-truth classes, we used the loss defined in equation (1), which differs from the optimization objective of the other methods. Furthermore, these methods may perform better with more careful parameter tuning.

We attribute HR2D’s performance to two factors. First, it builds on well-established practical strategies from RELION, such as reimplementing its rotation and shift search and frequency marching. Second, Hartigan’s algorithm weights each candidate assignment by its effect on the overall loss, yielding an alignment and assignment criterion that avoids the catastrophic failure of Lloyd’s algorithm in the cryo-EM regime. Compared with HR2D-Lloyd, the resulting algorithm is less sensitive to initialization (Fig. 2c–f), converges in fewer iterations (Figs. 3b–6b), and reaches solutions with a lower loss (equation (1)).

We expect that variations of Hartigan’s algorithm can improve 2D classification in existing and future software packages. We expect that the same principles can extend to 3D refinement and classification.

## Methods

### Image formation model

We consider the standard Fourier-domain image formation model for cryo-EM. Let 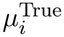 be the projection of the electron density of the biomolecule along the viewing direction of image *x*_*i*_, and let 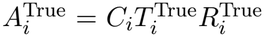 be its imaging operator, where *C*_*i*_ is the CTF of the image, 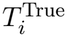 is an in-plane shift, and 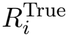 is an in-plane rotation. The image is then modeled as

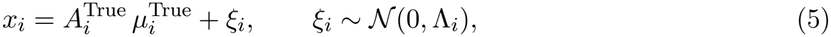

where Λ_*i*_ denotes the noise covariance, which we assume is diagonal in the Fourier domain.

For the purpose of this discussion, we assume the noise in the particle images to be white Gaussian noise with unit covariance, and in practice, we whiten the images by multiplying both sides of the model by 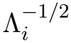, which gives

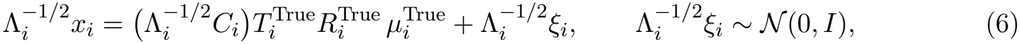

where we call 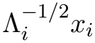 and 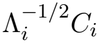 the whitened particle image and CTF, respectively. This leaves the structure of the imaging operator unchanged, since the whitened CTF remains diagonal. We therefore set Λ_*i*_ to the identity throughout and, with a slight abuse of notation, denote the whitened image and CTF by *x*_*i*_ and *C*_*i*_. The whitening filter is estimated as described in Estimation of the whitening filter.

### Implementation details

HR2D is implemented in PyTorch and adopts several ideas of RELION 5.0.^15^ We follow RELION’s strategy for computing the class averages, with rotations performed through bilinear interpolation. We find rotations and shifts with a coarse-to-fine search, and increase the resolution over iterations through frequency marching. As in RELION, the resolution of the coarse search depends on the particle diameter, which we set for each dataset as listed in Supplementary Table S2. After each iteration, we center each class average in the box and update the in-plane shifts of its particle images accordingly. We initialize both HR2D and HR2D-Lloyd by shuffling the images and distributing them among the *K* classes in turn, with uniformly random in-plane rotations and zero shifts.

In the simpler case where image rotation is numerically based on nearest-neighbor interpolation, *A*^H^*A* and *B*_*l*_ are diagonal, so the inverses in Hartigan’s Score (equation (4)) reduce to elementwise divisions and can be computed exactly at little cost. Our implementation supports nearest-neighbor rotations, with which the score is computed exactly. In practice, however, we use bilinear interpolation, as it produces higher-quality class averages. In this case, *B*_*l*_ is no longer diagonal, and computing the inverses exactly for every candidate class and alignment would be more expensive. Following RELION, we instead approximate *B*_*l*_ by the diagonal matrix whose entries are its row sums, *B*_*l*_**1**. We use the same approximation when computing the class averages and Hartigan’s Score. This approximation is exact in the case of nearest-neighbor interpolation.

#### Minibatching strategy

To reduce computational time, we process the particle images in batches. For each image in a batch, we estimate the rotation and shift and evaluate Hartigan’s Score against the class averages at the start of the batch. When we compare an image with its current class, we use the leave-one-out average of that class, computed without the image; the other class averages are used unchanged. All particle images in the batch are then assigned simultaneously to the class and alignment with the lowest score. Finally, we remove each image from its previous class and add it to its new one, and update the class averages accordingly. Images within the same batch therefore do not see the effect of each other’s assignments. The default batch size is 128.

We note that in the original online form, Hartigan’s algorithm avoids empty classes by construction, but when images are assigned in batches, all members of a class can leave it simultaneously, leaving it empty.

#### Differences from RELION

Besides the inherent differences between *k*-means and expectation–maximization in how particle images are assigned and class averages are computed, the key algorithmic differences are as follows. First, RELION treats the noise covariance as a parameter and estimates it during iterations, and it places a Gaussian prior on the class averages, whose covariance is also treated as a parameter and acts as a regularization term. Instead, we whiten the particle images before classification, as described below, and place no prior on the class averages. Second, in RELION the mask is defined by a user-set diameter in Ångstroms, while we use cryoSPARC’s mask definition: a soft circular mask with a cosine edge that decays from 0.85 to 0.99 of the box radius under default parameters. Third, since HR2D updates the class averages each time a batch has been reassigned, we update them locally instead of recomputing them from scratch. We add or subtract an image’s contributions to *B*_*k*_ and *b*_*k*_ (equation (3)) when it enters or leaves a class, respectively. This avoids a computationally expensive pass through all the data after every batch.

#### Estimation of the whitening filter

The image formation model assumes white noise of unit variance in every Fourier component, which we achieve by whitening the particle images. We estimate the noise power spectrum from a random subset ℛ of 5000 images (all images if there are fewer), using the corners of each *B* × *B* image, that is, the region ℳ inside the box but outside the inscribed disk, which we assume contains no particle density. Let |ℳ| be its number of pixels, **1**_ℳ_ its indicator, and *c*_*i*_ the mean of image *x*_*i*_ over ℳ. The estimate is

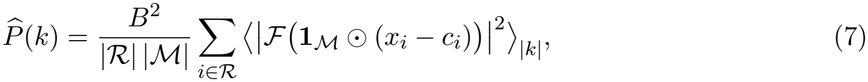

where ℱ is the unnormalized discrete Fourier transform and ⟨·⟩_|*k*|_ is the average over the Fourier components in the shell of radius |*k*|, rounded to the nearest integer. The factor *B*^2^*/*|ℳ| corrects for the fraction of the box covered by the corners. The whitening filter is 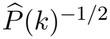, estimated once for the full dataset.

### Dataset preprocessing

We apply the same preprocessing to the particle images when running HR2D and HR2D-Lloyd, and when computing the *k*-means loss of every method. If needed, we first downsample the images by Fourier cropping. We subtract from each image its corner mean *c*_*i*_, the mean of its pixels in the region ℳ outside the inscribed disk, rescale it so that its whitened noise in ℳ has unit average power, and multiply it by a soft circular mask *w* with a cosine edge decaying from 0.85 to 0.99 of the box radius. Finally, we apply the whitening filter to its Fourier transform and divide by 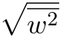, where *w*^2^ is the mean of 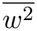 over the box, so the noise has unit power after masking. We multiply each image’s CTF by the same filter without the per-image rescaling factor.

### Simulated datasets

Both datasets consist of 128 × 128 pixel particle images, with a pixel size of 1.5 Å for the geometric shapes and 2.5 Å for hsp90, simulated with cryoJAX.^32^ For the geometric shapes, each template is a Gaussian mixture whose means are distributed to fill the corresponding shape. For hsp90, we use one of the conformations constructed in ref. 33, in which the two arm-like subunits are open in a skewed V-shape. We choose this conformation for its reduced symmetry. We selected its ten views to be as distinct as possible. We draw candidate directions from a HEALPix tessellation of the sphere, which is approximately uniform and equal-area, and select ten of them by farthest-point sampling: starting from a random candidate, each subsequent direction maximizes its minimum distance to those already selected. Since the in-plane rotation is estimated by the algorithms, we compute the distance between two candidates using only their viewing directions (the projection direction of the 3D volume) *a* and *b*, the unit vectors given by the elevation and azimuth angles, as *d*(*a, b*) = arccos |⟨*a, b*⟩|.

We generate each image independently: we draw its class uniformly from the *K* templates, and its CTF parameters, in-plane rotation, and in-plane shift uniformly from the ranges reported in Supplementary Table S1. We then add Gaussian white noise at a signal-to-noise ratio of 0.01, defined as the ratio between the variance of the signal within the inscribed disk of the box and the variance of the noise. We generate 200 × *K* images per dataset, that is, 800 for the geometric shapes and 2000 for hsp90, so that each class contains 200 images on average.

### 2D classification methods

For all experimental datasets, we use the particle stacks deposited in EMPIAR, Fourier-crop them to 128 × 128 pixels, keep only the CTF parameters, and discard the deposited rotations and shifts. We list the number of particles and the pixel size after cropping in Supplementary Table S2. All methods use *K* = 50 classes. HR2D and HR2D-Lloyd use cryoSPARC’s default soft mask, while RELION-EM and RELION-VDAM use a mask diameter based on the particle diameter: 410 Å for the 80S ribosome, 320 Å for the 50S assembly intermediates, 450 Å for the spliceosome, and 200 Å for hemagglutinin.

#### HR2D-Lloyd

HR2D-Lloyd is built on the same infrastructure as HR2D, but follows Lloyd’s *k*-means-like algorithm: each image is assigned to the class average closest in Euclidean distance, at the rotation and shift found by RELION’s search strategy. We process particle images in batches and update all class averages at once after assigning all images. This corresponds to RELION’s expectation–maximization algorithm in the limit of hard assignments and without a prior on the class averages.

#### RELION-EM

We run RELION 5.0.0^15^ for 25 EM iterations, using the default GUI parameters except for the particle diameter, which we set separately for each dataset: 410 Å for the 80S ribosome, 320 Å for the 50S assembly intermediates, 450 Å for the spliceosome, and 200 Å for hemagglutinin.

#### RELION-VDAM

We run RELION 5.0.0 for 200 VDAM iterations, using the default GUI parameters except for the particle diameter, which we set as in RELION-EM. In our analysis, we only report the *k*-means loss of RELION-VDAM at its final iteration. RELION-VDAM performs gradient-based optimization on subsets of the particles, so rotations and shifts are not available for all particles at each iteration. Its final iteration is a full pass through the dataset, whose output we use to compute the *k*-means loss.

#### cryoSPARC

We use cryoSPARC V5^17^ with the default parameters of its 2D Classification job, except for *K* = 50 and a maximum resolution set to the Nyquist resolution of each dataset after cropping. As with RELION-VDAM, we report cryoSPARC’s k-means loss only for its final iteration. Under default parameters, cryoSPARC processes subsets of the particles in its earlier iterations through an “online EM” strategy, so rotations and shifts are not available for all particles at each iteration. Its final iteration is a full pass through the dataset, whose output we use to compute the *k*-means loss.

#### AlignPCA2D

We use AlignPCA2D from Xmipp 3^21, 34^ with its default parameters, except for *K* = 50 and a maximum resolution set to the Nyquist resolution of each dataset after cropping. Like RELION-VDAM and cryoSPARC, AlignPCA2D processes subsets of the particles in its earlier iterations, so we only report the *k*-means loss of its final output, which covers the full dataset. Additionally, AlignPCA2D corrects the particles’ CTF with a Wiener filter before classifying them, so the class averages it produces differ in appearance from those of the other methods.

### Evaluation metrics

#### Normalized mutual information

We compare partitions using the normalized mutual information (NMI)^35^ as implemented in scikit-learn. NMI ranges from 0 for independent partitions to 1 for identical partitions up to relabeling. On the simulated datasets, we compute the NMI between each estimated partition and the ground-truth partition, and count a run as recovering the true partition when its NMI is at least 0.99. On the 80S ribosome dataset, we compute it between the partitions obtained by different methods (Supplementary Fig. S2).

#### The *k*-means loss

To compare methods, we compute the *k*-means loss on the whitened and masked particle images (see Dataset preprocessing). For each method, we compute the class averages with equation (2) and the loss with equation (1), using the assignments, rotations, and shifts estimated by that method. In our analysis, we report the excess loss per particle, (*L*(*S*_*method*_, **A**_*method*_) − *L*(*S*_*ref*_, **A**_*ref*_ ))*/N* . For the simulated datasets, the reference loss is the loss of the ground-truth partition, rotations, and shifts. For the experimental datasets, where no ground truth is available, it is the lowest final loss among all methods. We note that different algorithms define the loss slightly differently and use slightly different image processing.

### Computational cost

The computational cost of HR2D is comparable to that of RELION-EM, since each iteration compares every image with every class. The cost per iteration therefore scales as *O*(*NK*), where *N* is the number of particle images and *K* is the number of classes; the same holds for HR2D-Lloyd. RELION-VDAM and cryoSPARC reduce this cost by processing image minibatches in each iteration, so the cost per iteration depends on batch size rather than dataset size. In addition to processing subsets of the data, AlignPCA2D further reduces its computational cost by using principal component analysis to reduce image dimensionality early in the algorithm. Consequently, HR2D is slower than other methods except RELION-EM (Supplementary Table S3). On the benchmark datasets, all methods run on a single NVIDIA V100 GPU; HR2D is 15 to 28 times slower than cryoSPARC, 2 to 3.6 times slower than RELION-VDAM, 4 to 6.4 times slower than AlignPCA2D, and 1.5 to 2.4 times faster than RELION-EM.

## Data availability

The experimental datasets analyzed in this study are publicly available in the Electron Microscopy Public Image Archive (EMPIAR) under accession codes EMPIAR-10028 (80S ribosome), EMPIAR-10096 (hemagglutinin trimer), EMPIAR-10076 (50S ribosomal subunit assembly intermediates), and EMPIAR-10180 (pre-catalytic spliceosome). The simulated datasets, the results obtained by each method, and the metrics presented in the figures have been deposited in Zenodo at https://doi.org/10.5281/zenodo.24563010.

## Code availability

The code used in this publication is available on GitHub. The HR2D implementation, including HR2D-Lloyd, is available at https://github.com/Lederman-Group/HR2D. The scripts used to generate the figures are available at https://doi.org/10.5281/zenodo.24563010. A first-principles JAX reference implementation for developers is available at https://github.com/Lederman-Group/Hartigan-2D-Classification-jax.

## Use of generative AI

During the preparation of this work, the authors used Grammarly, Claude (Anthropic), and ChatGPT (OpenAI). Grammarly and Claude were used to improve spelling, grammar, and readability. ChatGPT was used to verify mathematical derivations. Claude was also used to assist in writing the HR2D code, adapting the preliminary implementation in JAX and reimplementing select RELION strategies. The authors reviewed and edited all text and code, and take full responsibility for the content of this article.

## Acknowledgements

The authors thank Amit Singer, Carlos Oscar Sorzano, José María Carazo, Adar Pfeffer, Debanjana Mahi, and Miro Astore for helpful discussions.

## Author contributions

D.S.S. and R.R.L. conceptualized and carried out the project. D.S.S. and R.Y. contributed to code development. D.S.S. prepared figures. D.S.S. and R.R.L. wrote the manuscript, with edits and feedback from all authors. All authors meet the criteria for authorship and have contributed meaningfully to this work.

## References

[1] Werner Kühlbrandt. The Resolution Revolution. Science, 343(6178):1443–1444, March 2014.

[2] Alan M. Roseman. Particle finding in electron micrographs using a fast local correlation algorithm. Ultramicroscopy, 94(3-4):225–236, April 2003.

[3] James Z. Chen and Nikolaus Grigorieff. SIGNATURE: A single-particle selection system for molecular electron microscopy. Journal of Structural Biology, 157(1):168–173, January 2007.

[4] Sjors H. W. Scheres. Semi-automated selection of cryo-EM particles in RELION-1.3. Journal of Structural Biology, 189(2):114–122, February 2015.

[5] CryoSPARC Team, Kelly Barber, Hannah Bridges, Suhail Dawood, Katherine Elder, Nick Frasser, Fiona Hu, Serena Liu, Michael McLean, Ryan Narine, Telisha Ng, Valentin Peretroukhin, Ali Punjani, Harris Snyder, Kye Stachowski, Wolfram Tempel, Saara Virani, Rich Waldo, Christina Wang, and Nicholas Wong. End-to-end automation of repeat-target cryo-EM structure determination in CryoSPARC. Preprint at 10.1101/2025.10.17.682689, 2025. bioRxiv.

[6] Joachim Frank, Brian Shimkin, and Helen Dowse. SPIDER—A modular software system for electron image processing. Ultramicroscopy, 6(1):343–357, January 1981.

[7] Michael Hohn, Grant Tang, Grant Goodyear, P. R. Baldwin, Zhong Huang, Pawel A. Penczek, Chao Yang, Robert M. Glaeser, Paul D. Adams, and Steven J. Ludtke. SPARX, a new environment for Cryo-EM image processing. Journal of Structural Biology, 157(1):47–55, January 2007.

[8] Toshio Moriya, Michael Saur, Markus Stabrin, Felipe Merino, Horatiu Voicu, Zhong Huang, Pawel A. Penczek, Stefan Raunser, and Christos Gatsogiannis. High-resolution single particle analysis from electron cryo-microscopy images using SPHIRE. Journal of Visualized Experiments, 123:e55448, 2017.

[9] J. MacQueen. Some methods for classification and analysis of multivariate observations. In L. M. Le Cam and J. Neyman, editors, Proceedings of the Fifth Berkeley Symposium on Mathematical Statistics and Probability, volume 1, pages 281–297, Berkeley, CA, 1967. University of California Press.

[10] Stuart Lloyd. Least squares quantization in PCM. IEEE Transactions on Information Theory, 28(2):129–137, 1982.

[11] Pawel Penczek, Michael Radermacher, and Joachim Frank. Three-dimensional reconstruction of single particles embedded in ice. Ultramicroscopy, 40(1):33–53, January 1992.

[12] Zhengfan Yang, Jia Fang, Johnathan Chittuluru, Francisco J. Asturias, and Pawel A. Penczek. Iterative Stable Alignment and Clustering of 2D Transmission Electron Microscope Images. Structure (London, England : 1993), 20(2):237–247, February 2012.

[13] Fabian Schöenfeld, Markus Stabrin, Tanvir R. Shaikh, Thorsten Wagner, and Stefan Raunser. Accelerated 2D Classification With ISAC Using GPUs. Frontiers in Molecular Biosciences, 9, July 2022.

[14] Yaofang Xu, Jiayi Wu, Chang-Cheng Yin, and Youdong Mao. Unsupervised Cryo-EM Data Clustering through Adaptively Constrained K-Means Algorithm. PLoS ONE, 11(12):e0167765, December 2016.

[15] Sjors H. W. Scheres. RELION: Implementation of a Bayesian approach to cryo-EM structure determination. Journal of Structural Biology, 180(3):519–530, December 2012.

[16] Timothy Grant, Alexis Rohou, and Nikolaus Grigorieff. cisTEM, user-friendly software for single-particle image processing. eLife, 7:e35383, 2018.

[17] Ali Punjani, John L. Rubinstein, David J. Fleet, and Marcus A. Brubaker. cryoSPARC: Algorithms for rapid unsupervised cryo-EM structure determination. Nature Methods, 14(3):290–296, March 2017.

[18] Arthur P Dempster, Nan M Laird, and Donald B Rubin. Maximum likelihood from incomplete data via the EM algorithm. Journal of the Royal Statistical Society: Series B (Methodological), 39(1):1–22, 1977.

[19] Guang Tang, Liwei Peng, Philip R. Baldwin, Deepinder S. Mann, Wen Jiang, Ian Rees, and Steven J. Ludtke. EMAN2: An extensible image processing suite for electron microscopy. Journal of Structural Biology, 157(1):38–46, January 2007.

[20] Zhizhen Zhao and Amit Singer. Rotationally invariant image representation for viewing direction classification in cryo-EM. Journal of Structural Biology, 186(1):153–166, April 2014.

[21] E. Ramírez-Aportela, O. L. Zarrabeitia, Y. C. Fonseca, T. Ceska, S. Subramaniam, J. M. Carazo, and C. O. S. Sorzano. AlignPCA-2D: PCA-reduced Euclidean vector alignment for 2D classification in cryo-EM. Acta Crystallographica Section D: Structural Biology, 82(7):727–739, July 2026.

[22] C. O. S. Sorzano, R. Marabini, J. Velázquez-Muriel, J. R. Bilbao-Castro, S. H. W. Scheres, J. M. Carazo, and A. Pascual-Montano. XMIPP: A new generation of an open-source image processing package for electron microscopy. Journal of Structural Biology, 148(2):194–204, November 2004.

[23] Roy R. Lederman, David Silva-Sánchez, Ziling Chen, Gilles Mordant, Amnon Balanov, and Tamir Bendory. The catastrophic failure of the k-means algorithm in high dimensions, and how Hartigan’s algorithm avoids it. In Proceedings of the 43rd International Conference on Machine Learning, volume 306 of Proceedings of Machine Learning Research, Seoul, South Korea, 2026. PMLR.

[24] John A Hartigan. Clustering algorithms. John Wiley & Sons, Inc., 1975.

[25] Wilson Wong, Xiao-chen Bai, Alan Brown, Israel S Fernandez, Eric Hanssen, Melanie Condron, Yan Hong Tan, Jake Baum, and Sjors HW Scheres. Cryo-EM structure of the Plasmodium falciparum 80S ribosome bound to the anti-protozoan drug emetine. eLife, 3:e03080, June 2014.

[26] Yong Zi Tan, Philip R Baldwin, Joseph H Davis, James R Williamson, Clinton S Potter, Bridget Carragher, and Dmitry Lyumkis. Addressing preferred specimen orientation in single-particle cryo-EM through tilting. Nature Methods, 14(8):793–796, August 2017.

[27] Minkyu Jeon, Rishwanth Raghu, Miro Astore, Geoffrey Woollard, Ryan Feathers, Alkin Kaz, Sonya M. Hanson, Pilar Cossio, and Ellen D. Zhong. Cryobench: Diverse and challenging datasets for the heterogeneity problem in cryo-em. In Advances in Neural Information Processing Systems, 2024.

[28] Miro A. Astore, Geoffrey Woollard, David Silva-Sánchez, Wenda Zhou, Mykhailo Kopylov, Khanh Dao Duc, Roy R. Lederman, Yilai Li, Yi Zhou, Jing Yuan, Fei Ye, Quanquan Gu, Rémi Vuillemot, Slavica Jonic, Lan Dang, Steven J. Ludtke, Hannah Bridges, Serena Liu, Michael McLean, Valentin Peretroukhin, Johannes Schwab, Eduardo R. Cruz-Chú, Peter Schwander, Marc Aurèle Gilles, Amit Singer, David Herreros, Jose-Maria Carazo, Carlos O.S. Sorzano, J. Ryan Feathers, Ellen D. Zhong, Nikolaus Grigorieff, Pilar Cossio, and Sonya M. Hanson. The inaugural Flatiron Institute cryo-EM conformational heterogeneity challenge. Preprint at 10.1101/2025.07.18.665582, 2025.

[29] J. Ryan Feathers, Robert C. Heeter, Geoffrey Woollard, Sonya M. Hanson, Pilar Cossio, Joel Greer, Tom Burnley, and Ellen D. Zhong. The CAHRA challenge: A community-wide assessment of cryo-EM heterogeneous reconstruction algorithms. Preprint at 10.64898/2026.09.15.751515, 2026.

[30] Joseph H. Davis, Yong Zi Tan, Bridget Carragher, Clinton S. Potter, Dmitry Lyumkis, and James R. Williamson. Modular assembly of the bacterial large ribosomal subunit. Cell, 167(6):1610–1622.e15, 2016.

[31] Clemens Plaschka, Pei-Chun Lin, and Kiyoshi Nagai. Structure of a pre-catalytic spliceosome. Nature, 546(7660):617–621, June 2017.

[32] M. J. O’Brien, D. Silva-Sánchez, G. Woollard, K. Je, S. M. Hanson, D. J. Needleman, P. Cossio, E. H. Thiede, and M. A. Astore. CryoJAX: A cryo-electron microscopy image-simulation library in JAX. Acta Crystallographica Section D: Structural Biology, 82(3):155–167, March 2026.

[33] Evan Seitz, Francisco Acosta-Reyes, Peter Schwander, and Joachim Frank. Simulation of cryo-EM ensembles from atomic models of molecules exhibiting continuous conformations. Preprint at 10.1101/864116, December 2019.

[34] J.M. de la Rosa-Trevín, J. Otón, R. Marabini, A. Zaldívar, J. Vargas, J.M. Carazo, and C.O.S. Sorzano. Xmipp 3.0: An improved software suite for image processing in electron microscopy. Journal of Structural Biology, 184(2):321–328, 2013.

[35] Alexander Strehl and Joydeep Ghosh. Cluster ensembles — a knowledge reuse framework for combining multiple partitions. Journal of Machine Learning Research, 3:583–617, 2002.

