## Supplementary Information for "The Case for Greed in Cryo-EM 2D Classification"


#### Supplementary Note 1: Lloyd's and Hartigan's algorithms for the $k$-means problem

Given samples $x_1, \ldots, x_N$, the $k$-means problem seeks a partition $S = \{S_k\}_{k=1}^{K}$ of the samples that minimizes the within-class sum of squares,

$$L(S) := \sum_{k=1}^{K} \sum_{i \in S_k} \left\| x_i - \mu(S_k) \right\|^2, \tag{S1}$$

where $\mu(S_k)$ is the average of the samples in class $S_k$.

Lloyd's algorithm, typically known as *the* $k$-means algorithm, is the main approach to solving the $k$-means problem. It minimizes equation (S1) by alternating between two steps until the assignments no longer change.

**Averaging.** Given the assignments, each class average is recomputed as the mean of the samples assigned to it,

$$\mu(S_k) = \frac{1}{|S_k|} \sum_{i \in S_k} x_i, \tag{S2}$$

which is the minimizer of equation (S1) over $\mu(S_k)$ for a fixed partition.

**Lloyd's assignment.** Given the class averages, each sample is assigned to the nearest one in Euclidean distance,

$$z_i = \underset{k \in [K]}{\arg\min} \left\| x_i - \mu(S_k) \right\|^2. \tag{S3}$$

Lloyd's algorithm is a batch algorithm: it updates all assignments before updating the averages.

Hartigan's algorithm also alternates between averaging and assignment steps, with two main differences. First, it is an online algorithm, meaning that samples are reassigned one at a time and the class averages are updated after each reassignment. Second, it is a greedy algorithm in which each sample is assigned to minimize the $k$-means loss, rather than its Euclidean distance to the class averages.

**Hartigan's assignment.** As in the main text, it is convenient to treat the sample under consideration, $x_j$, as a new sample being added to a previously classified dataset. That is, we have a partition $S = \{S_l\}_{l=1}^{K}$ of the remaining samples, so that $j \notin S_l$ for every $l$, with class averages $\mu(S_l)$. Inserting $x_j$ into class $S_l$ leaves the loss of the other classes unchanged and increases that of $S_l$ by

$$\Delta_{\mathrm{H}}^2(x_j, l) := \frac{|S_l|}{|S_l| + 1} \left\| x_j - \mu(S_l) \right\|^2, \tag{S4}$$

which we refer to as Hartigan's Score. Minimizing the $k$-means loss over the assignment of $x_j$ is therefore equivalent to minimizing the score,

$$z_j = \underset{l \in [K]}{\arg\min}\, \Delta_{\mathrm{H}}^2(x_j, l). \tag{S5}$$

Hartigan's Score for 2D classification (equation (4)) reduces to equation (S4) when all imaging operators are the identity, in which case $B_l = |S_l|\, I$.

In practice, the sample does not need to be extracted from its class. Let $S_l$ denote the current partition, including $x_j$ in its current class, and let $\mu(S_l)$ denote the class averages. Hartigan's Score can be computed directly as

$$\Delta_{\mathrm{H}}^2(x_j, l) = \begin{cases} \dfrac{|S_l|}{|S_l| + 1} \left\| x_j - \mu(S_l) \right\|^2, & j \notin S_l, \\ \dfrac{|S_l|}{|S_l| - 1} \left\| x_j - \mu(S_l) \right\|^2, & j \in S_l. \end{cases} \tag{S6}$$

The first case is the increase in loss from adding $x_j$ to a class that does not contain it, and the second is the decrease from removing $x_j$ from its current class, which equals the cost of keeping it there. If $x_j$ is the only member of its class, its score for that class is zero.

#### Supplementary Note 2: Derivation of Hartigan's Score for 2D classification

In the Results, we introduced Hartigan's $k$-means algorithm, a greedy, online variant of Lloyd's $k$-means. As described there, to reassign an image, the algorithm treats it as a new sample in the dataset that is not currently assigned to any class. The image is then added to the class $S_l$ with the imaging operator $A$ that minimizes the $k$-means loss. Here, we derive the closed form of this increase in the loss, given in equation (4) of the main text.

Throughout, $x_j$ is the image under consideration, $S = \{S_1, \ldots, S_K\}$ is the current partition of the remaining images, so that $j \notin S_l$ for every $l$, and $\mathbf{A} = \{A_i\}_{i \neq j}$ denotes the collection of imaging operators for those images. For a class $S_l$, we write its contribution to the $k$-means loss as

$$\ell(S_l) := \sum_{i \in S_l} \left\| x_i - A_i\, \mu(S_l) \right\|^2 = \min_{\mu} \sum_{i \in S_l} \| x_i - A_i\, \mu \|^2, \tag{S7}$$

so that $L(S, \mathbf{A}) = \sum_{l=1}^{K} \ell(S_l)$, with $\mu(S_l)$, $B_l$, and $b_l$ as in equations (2) and (3). We assume that $B_l$ is invertible. Inserting $x_j$ into $S_l$ with imaging operator $A$ adds one term to the least-squares problem of equation (2). We write $\ell\big(S_l \cup \{j\}; A\big)$ for the resulting contribution to the loss, and $\mu_l^+(A)$ for the resulting class average, i.e., the solution of

$$\big(B_l + A^{\mathsf{H}} A\big)\, \mu_l^+(A) = b_l + A^{\mathsf{H}} x_j. \tag{S8}$$

Since only the class $S_l$ changes, the $k$-means loss after insertion is

$$L_j^+(l, A) = L(S, \mathbf{A}) - \ell(S_l) + \ell\big(S_l \cup \{j\}; A\big), \tag{S9}$$

and Hartigan's Score can be computed as

$$\Delta_H^2(x_j, l, A) = \ell\big(S_l \cup \{j\}; A\big) - \ell(S_l). \tag{S10}$$

To derive the final expression of Hartigan's Score (equation (4)), we consider the following standard property of least-squares problems.

**Lemma 1** (Displacement from the least-squares solution)**.** *Let $\{x_i\}_{i\in\mathcal{I}}$ be a set of images with imaging operators $\{A_i\}_{i\in\mathcal{I}}$, let $B := \sum_{i\in\mathcal{I}} A_i^{\mathsf{H}} A_i$ and $b := \sum_{i\in\mathcal{I}} A_i^{\mathsf{H}} x_i$, and let $\mu$ satisfy $B\mu = b$. Then for every $y \in \mathbb{C}^d$,*

$$\sum_{i\in\mathcal{I}} \|x_i - A_i\, y\|^2 = \sum_{i\in\mathcal{I}} \|x_i - A_i\, \mu\|^2 + \left\|B^{1/2}(\mu - y)\right\|^2. \tag{S11}$$

*Proof.* Write $x_i - A_i y = (x_i - A_i\mu) + A_i(\mu - y)$ and expand the squared norm,

$$\sum_{i\in\mathcal{I}} \|x_i - A_i y\|^2 = \sum_{i\in\mathcal{I}} \|x_i - A_i\mu\|^2 + 2\,\mathrm{Re} \sum_{i\in\mathcal{I}} \big\langle x_i - A_i\mu,\, A_i(\mu - y)\big\rangle + \sum_{i\in\mathcal{I}} \|A_i(\mu - y)\|^2.$$

The cross term vanishes using the adjoint identity and the normal equations, $B\mu = b$,

$$\sum_{i\in\mathcal{I}} \big\langle x_i - A_i\mu,\, A_i(\mu - y)\big\rangle = \Big\langle \sum_{i\in\mathcal{I}} A_i^{\mathsf{H}} x_i - \Big(\sum_{i\in\mathcal{I}} A_i^{\mathsf{H}} A_i\Big)\mu,\, \mu - y\Big\rangle = \langle b - B\mu,\, \mu - y\rangle = 0.$$

The last term is $\sum_{i\in\mathcal{I}} (\mu - y)^{\mathsf{H}} A_i^{\mathsf{H}} A_i (\mu - y) = (\mu - y)^{\mathsf{H}} B (\mu - y) = \|B^{1/2}(\mu - y)\|^2$, where $B^{1/2}$ is the positive semidefinite square root of $B$. $\square$

To recover Hartigan's Score, we split $\ell\big(S_l \cup \{j\}; A\big)$, evaluated at its minimizer $\mu_l^+(A)$, into the contributions of the images in $S_l$ and of $x_j$,

$$\ell\big(S_l \cup \{j\}; A\big) = \sum_{i\in S_l} \big\|x_i - A_i\, \mu_l^+(A)\big\|^2 + \big\|x_j - A\, \mu_l^+(A)\big\|^2, \tag{S12}$$

and apply Lemma 1 to the sum over $S_l$ with $y = \mu_l^+(A)$ to obtain

$$\ell\big(S_l \cup \{j\}; A\big) = \ell(S_l) + \big\|B_l^{1/2}\big(\mu(S_l) - \mu_l^+(A)\big)\big\|^2 + \big\|x_j - A\, \mu_l^+(A)\big\|^2. \tag{S13}$$

By equation (S10), Hartigan's Score is then

$$\Delta_H^2(x_j, l, A) = \big\|B_l^{1/2}\big(\mu(S_l) - \mu_l^+(A)\big)\big\|^2 + \big\|x_j - A\, \mu_l^+(A)\big\|^2. \tag{S14}$$

The first term is the squared $B_l$-weighted displacement of the class average; the second is the squared residual norm for $x_j$ against the updated average. Since both terms depend on the updated class average $\mu_l^+(A)$, we now express them in terms of the original class average $\mu(S_l)$, through the residual $r_l(A) := x_j - A\, \mu(S_l)$.

**Displacement of the class average.** Subtracting $\mu(S_l) = B_l^{-1} b_l$ from the solution of equation (S8) gives

$$\begin{aligned}
\mu_l^+(A) - \mu(S_l) &= \Big(\big(B_l + A^{\mathsf{H}} A\big)^{-1} - B_l^{-1}\Big) b_l + \big(B_l + A^{\mathsf{H}} A\big)^{-1} A^{\mathsf{H}} x_j \\
&= -\big(B_l + A^{\mathsf{H}} A\big)^{-1} A^{\mathsf{H}} A\, B_l^{-1} b_l + \big(B_l + A^{\mathsf{H}} A\big)^{-1} A^{\mathsf{H}} x_j \\
&= \big(B_l + A^{\mathsf{H}} A\big)^{-1} A^{\mathsf{H}} \big(x_j - A\, \mu(S_l)\big) = \big(B_l + A^{\mathsf{H}} A\big)^{-1} A^{\mathsf{H}} r_l(A),
\end{aligned} \tag{S15}$$

where the second line uses the identity $(C + D)^{-1} - C^{-1} = -(C + D)^{-1} D\, C^{-1}$ with $C = B_l$ and $D = A^{\mathsf{H}} A$. Writing

$$W_1 := B_l^{1/2} \big(B_l + A^{\mathsf{H}} A\big)^{-1} A^{\mathsf{H}}, \tag{S16}$$

the first term of equation (S14) is $\big\|W_1\, r_l(A)\big\|^2$.

**Residual against the augmented class average.** Substituting equation (S15) into $x_j - A\,\mu_l^+(A)$ gives

$$
\begin{aligned}
x_j - A\,\mu_l^+(A) &= \big(x_j - A\,\mu(S_l)\big) - A\big(\mu_l^+(A) - \mu(S_l)\big) \\
&= \Big(I - A\big(B_l + A^{\mathsf{H}}A\big)^{-1}A^{\mathsf{H}}\Big) r_l(A),
\end{aligned}
\tag{S17}
$$

so with

$$
W_2 := I - A\big(B_l + A^{\mathsf{H}}A\big)^{-1}A^{\mathsf{H}} \tag{S18}
$$

the second term of equation (S14) is $\big\|W_2\,r_l(A)\big\|^2$.

Putting everything together, Hartigan's Score is a quadratic form in the residual,

$$
\Delta_H^2(x_j, l, A) = \big\|W_1\,r_l(A)\big\|^2 + \big\|W_2\,r_l(A)\big\|^2 = r_l(A)^{\mathsf{H}}\Big(W_1^{\mathsf{H}}W_1 + W_2^{\mathsf{H}}W_2\Big) r_l(A). \tag{S19}
$$

Using the Hermitian symmetry of $B_l^{1/2}$ and of $\big(B_l + A^{\mathsf{H}}A\big)^{-1}$,

$$
W_1^{\mathsf{H}}W_1 = A\big(B_l + A^{\mathsf{H}}A\big)^{-1}B_l\big(B_l + A^{\mathsf{H}}A\big)^{-1}A^{\mathsf{H}}, \tag{S20}
$$

while expanding the square of $W_2$ gives

$$
W_2^{\mathsf{H}}W_2 = I - 2A\big(B_l + A^{\mathsf{H}}A\big)^{-1}A^{\mathsf{H}} + A\big(B_l + A^{\mathsf{H}}A\big)^{-1}A^{\mathsf{H}}A\big(B_l + A^{\mathsf{H}}A\big)^{-1}A^{\mathsf{H}}. \tag{S21}
$$

Adding the two,

$$
\begin{aligned}
W_1^{\mathsf{H}}W_1 + W_2^{\mathsf{H}}W_2 &= I - 2A\big(B_l + A^{\mathsf{H}}A\big)^{-1}A^{\mathsf{H}} + A\big(B_l + A^{\mathsf{H}}A\big)^{-1}\big(B_l + A^{\mathsf{H}}A\big)\big(B_l + A^{\mathsf{H}}A\big)^{-1}A^{\mathsf{H}} \\
&= I - A\big(B_l + A^{\mathsf{H}}A\big)^{-1}A^{\mathsf{H}} = W_2,
\end{aligned}
\tag{S22}
$$

and therefore

$$
\begin{aligned}
\Delta_H^2(x_j, l, A) &= r_l(A)^{\mathsf{H}}W_2\,r_l(A) \\
&= \big\|r_l(A)\big\|^2 - r_l(A)^{\mathsf{H}}A\big(B_l + A^{\mathsf{H}}A\big)^{-1}A^{\mathsf{H}}r_l(A).
\end{aligned}
$$

Writing the last term as a squared norm and substituting $r_l(A) = x_j - A\,\mu(S_l)$, we recover Hartigan's Score,

$$
\Delta_H^2(x_j, l, A) = \big\|x_j - A\,\mu(S_l)\big\|^2 - \Big\|\big(B_l + A^{\mathsf{H}}A\big)^{-1/2}A^{\mathsf{H}}\big(x_j - A\,\mu(S_l)\big)\Big\|^2. \tag{4}
$$

### Supplementary Algorithms

**Supplementary Algorithm 1** Lloyd's $k$-means algorithm

**Input:** Samples $x_1, \ldots, x_N$; initial assignments $z_1, \ldots, z_N \in [K]$
**Output:** Assignments $z_1, \ldots, z_N$ and class averages $\mu(S_1), \ldots, \mu(S_K)$

**repeat**
  **for** $k = 1, \ldots, K$ **do**
    $S_k \leftarrow \{i : z_i = k\}$
    Compute $\mu(S_k)$ with equation (S2)
  **end for**
  **for** $i = 1, \ldots, N$ **do**
    $z_i \leftarrow \arg\min_{k \in [K]} \|x_i - \mu(S_k)\|^2$ {equation (S3)}
  **end for**
**until** no assignment changes

**Supplementary Algorithm 2** Hartigan's $k$-means algorithm

**Input:** Samples $x_1, \ldots, x_N$; initial assignments $z_1, \ldots, z_N \in [K]$
**Output:** Assignments $z_1, \ldots, z_N$ and class averages $\mu(S_1), \ldots, \mu(S_K)$
**for** $k = 1, \ldots, K$ **do**
  $S_k \leftarrow \{i : z_i = k\}$
  Compute $\mu(S_k)$ with equation (S2)
**end for**
**repeat**
  **for** $j = 1, \ldots, N$ **do**
    $z_j \leftarrow \arg\min_{l \in [K]} \Delta_{\mathrm{H}}^2(x_j, l)$ {equation (S6)}
    **if** $z_j$ changed from $k$ to $l$ **then**
      $S_k \leftarrow S_k \setminus \{j\}, \quad S_l \leftarrow S_l \cup \{j\}$
      Update $\mu(S_k)$ and $\mu(S_l)$ with equation (S2)
    **end if**
  **end for**
**until** no assignment changes

**Supplementary Algorithm 3** Hartigan 2D classification (HR2D)

**Input:** whitened images $x_1, \ldots, x_N$, CTF operators $C_1, \ldots, C_N$, number of classes $K$, number of iterations $n_{\mathrm{iter}}$, batch size $b$
**Output:** assignments $z_1, \ldots, z_N$, imaging operators $A_1, \ldots, A_N$, class averages $\mu(S_1), \ldots, \mu(S_K)$
shuffle the images and set $z_i \leftarrow i \bmod K$ for $i = 1, \ldots, N$
draw $\psi_i \sim \mathcal{U}[0^\circ, 360^\circ)$, set $s_i \leftarrow 0$ and $A_i \leftarrow C_i T_{s_i} R_{\psi_i}$ for $i = 1, \ldots, N$
$S_k \leftarrow \{i : z_i = k\}$ and compute $\mu(S_k)$ with equation (2) for $k = 1, \ldots, K$
**for** $t = 1$ **to** $n_{\mathrm{iter}}$ **do**
  split a random permutation of $1, \ldots, N$ into batches of $b$ images
  **for** each batch $B$ **do**
    **for all** $i \in B$ **do**
      **for** $k = 1$ **to** $K$ **do**
        $A_{ik} \leftarrow \arg\min_A \Delta_H^2(x_i, k, A)$, by RELION's rotation and shift search {$S_k \setminus \{i\} = S_k$ unless $k = z_i$}
      **end for**
      $(z_i', A_i') \leftarrow \arg\min \Delta_H^2(x_i, k, A)$ over the candidates $(k, A_{ik})$ for non-empty $S_k \setminus \{i\}$ and "stay" $(z_i, A_i)$ (equation (4)) {if $x_i$ is the only member of its class, set the score so it stays}
    **end for**
    **for all** $i \in B$ **do**
      $S_{z_i} \leftarrow S_{z_i} \setminus \{i\}, \quad (z_i, A_i) \leftarrow (z_i', A_i'), \quad S_{z_i} \leftarrow S_{z_i} \cup \{i\}$
    **end for**
    update $\mu(S_k)$ for every class that changed, by subtracting and adding the contributions of the images that left or joined it
  **end for**
  center each class average $\mu(S_k)$ and update its members' shifts accordingly
  update $R$ with RELION's frequency-marching rule, and recompute $\mu(S_k)$ for $k = 1, \ldots, K$ at the new radius
**end for**

**Supplementary Algorithm 4** HR2D-Lloyd 2D classification

**Input:** whitened images $x_1, \ldots, x_N$, CTF operators $C_1, \ldots, C_N$, number of classes $K$, number of iterations $n_{\text{iter}}$

**Output:** assignments $z_1, \ldots, z_N$, imaging operators $A_1, \ldots, A_N$, class averages $\mu(S_1), \ldots, \mu(S_K)$

shuffle the images and set $z_i \leftarrow i \bmod K$ for $i = 1, \ldots, N$<br>
draw $\psi_i \sim \mathcal{U}[0^\circ, 360^\circ)$, set $s_i \leftarrow 0$ and $A_i \leftarrow C_i T_{s_i} R_{\psi_i}$ for $i = 1, \ldots, N$<br>
**for** $t = 1$ **to** $n_{\text{iter}}$ **do**

- **for** $k = 1$ **to** $K$ **do**
  - $S_k \leftarrow \{i : z_i = k\}$ and compute $\mu(S_k)$ from $\{(x_i, A_i)\}_{i \in S_k}$ with equation (2)
- **end for**
- **for** $i = 1$ **to** $N$ **do**
  - $(z_i, A_i) \leftarrow \arg\min_{k \in [K],\, A} \|x_i - A\,\mu(S_k)\|^2$ over non-empty classes, by RELION's rotation and shift search
- **end for**
- center each class average $\mu(S_k)$ and update its members' shifts accordingly
- update $R$ with RELION's frequency-marching rule, and recompute $\mu(S_k)$ for $k = 1, \ldots, K$ at the new radius

**end for**<br>
compute $\mu(S_1), \ldots, \mu(S_K)$ from the final assignments and imaging operators with equation (2)

### Supplementary Figures

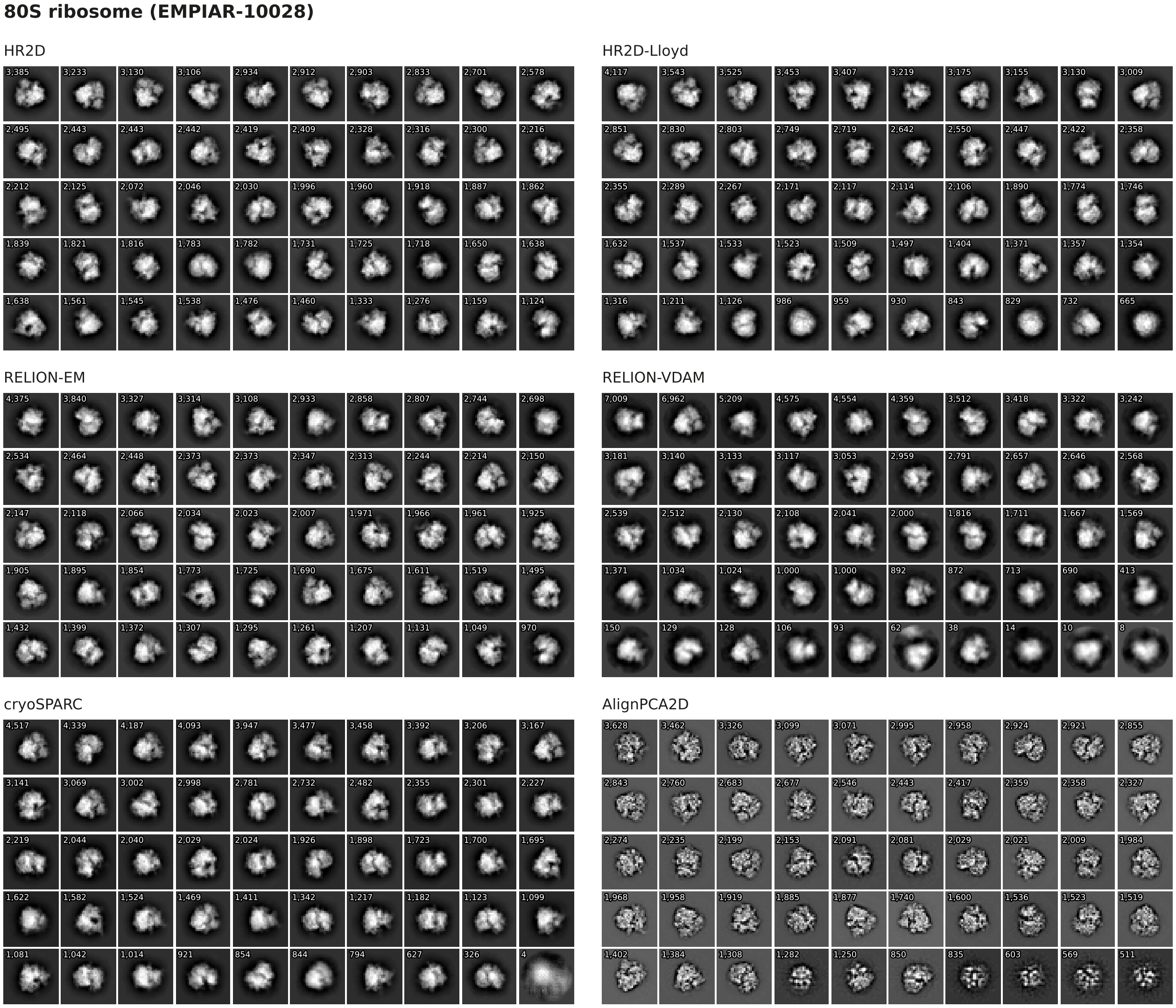


Supplementary Figure S1: **All class averages for the 80S ribosome dataset (EMPIAR-10028).** The 50 classes obtained by each method, ordered by the number of particles assigned to them (top-left corner of each class average).

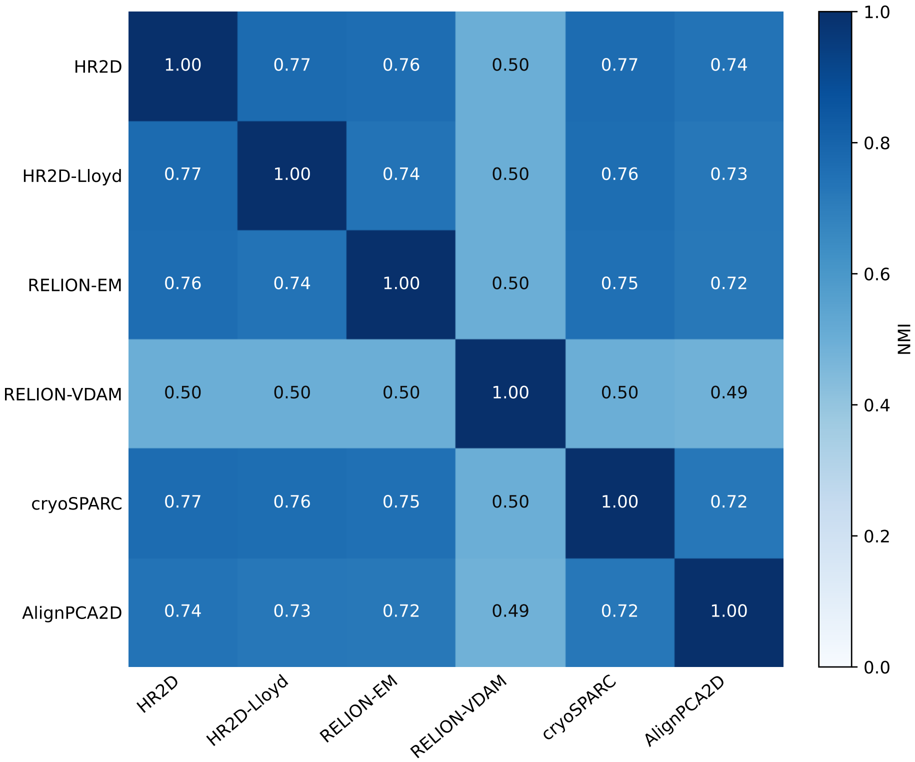


Supplementary Figure S2: **Agreement between the partitions obtained by different methods on the 80S ribosome dataset (EMPIAR-10028).** Normalized mutual information (NMI) between the class assignments ($K = 50$ classes) of each pair of methods, computed over all 105,247 particles. Values close to 1 indicate that two methods group the particles similarly.

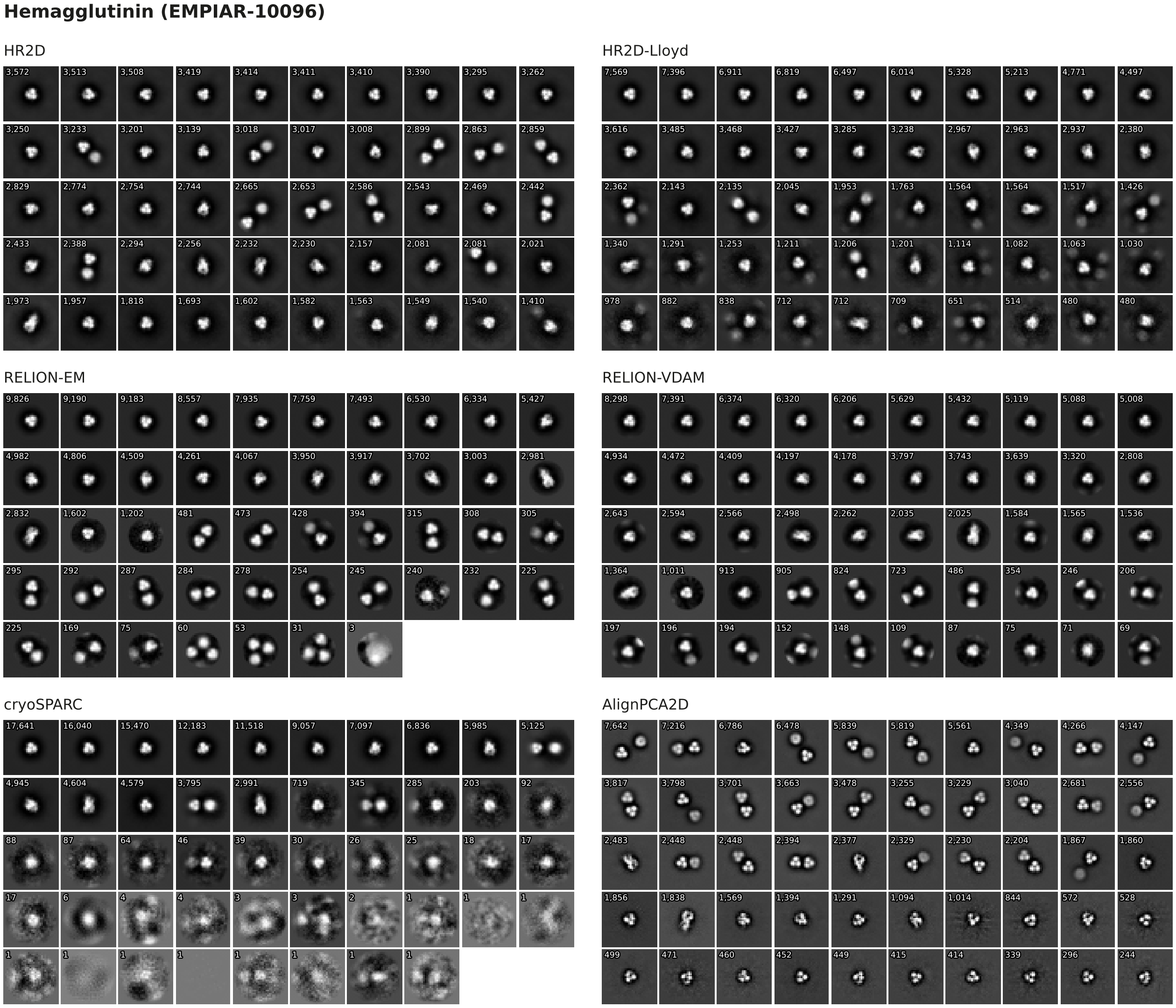


Supplementary Figure S3: **All class averages for the influenza hemagglutinin trimer dataset (EMPIAR-10096).** The 50 classes obtained by each method, ordered by the number of particles assigned to them (top-left corner of each class average).

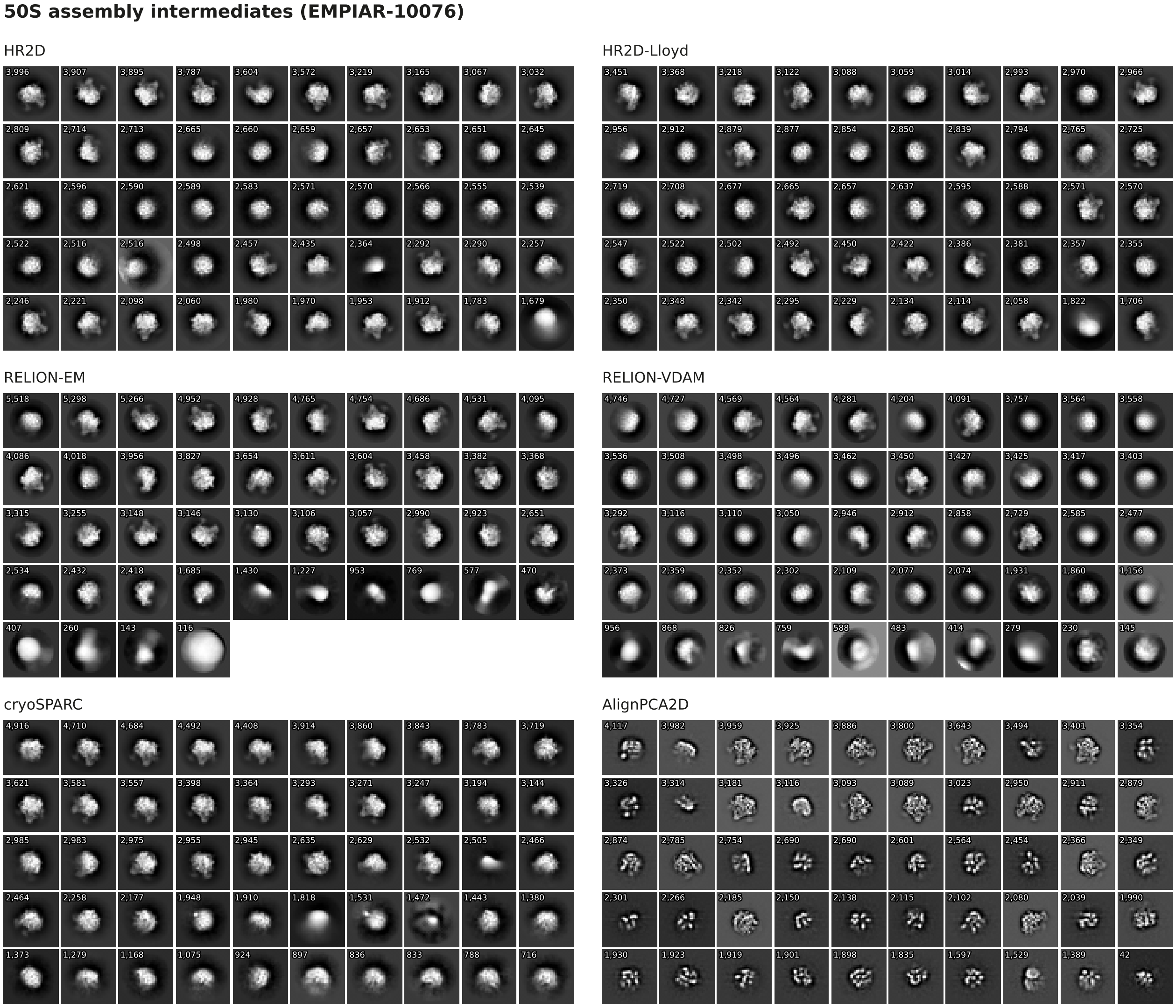


Supplementary Figure S4: **All class averages for the bL17-depleted 50S ribosomal subunit assembly intermediates dataset (EMPIAR-10076).** The 50 classes obtained by each method, ordered by the number of particles assigned to them (top-left corner of each class average).

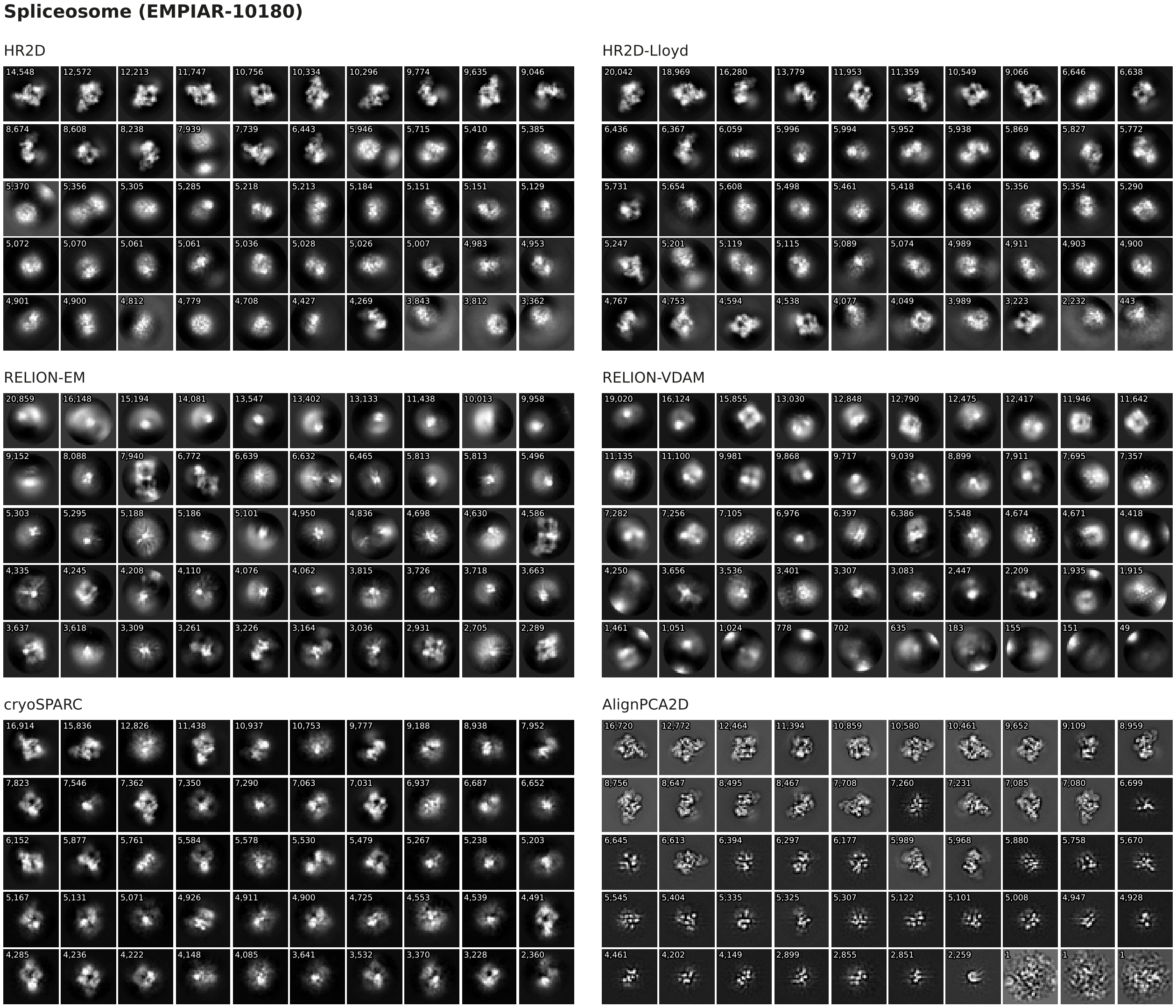


Supplementary Figure S5: **All class averages for the pre-catalytic spliceosome dataset (EMPIAR-10180).** The 50 classes obtained by each method, ordered by the number of particles assigned to them (top-left corner of each class average).

### Supplementary Tables

Supplementary Table S1: **Simulation parameters for the geometric shapes and hsp90 datasets.**

| Parameter | Value | Unit |
|---|:---:|---|
| Voltage | 300 | kV |
| Spherical aberration | 2.7 | mm |
| Defocus | $[6725, 29000]$ | Å |
| Astigmatism | $[0, 1645]$ | Å |
| Astigmatism angle | $[-90, 90]$ | deg |
| Box size | 128 | px |
| Signal-to-noise ratio | 0.01 | – |
| In-plane shift, $q$ | 0.2 | – |
| In-plane rotation | $[-180, 180]$ | deg |

For each image, parameters listed as ranges are sampled uniformly from those ranges, independently across images. All parameters are shared between the two datasets except the pixel size, which is 1.5 Å for the geometric shapes and 2.5 Å for hsp90. The in-plane shift along each axis is drawn uniformly from $[-qBp/2, qBp/2]$, where $B$ is the box size in pixels and $p$ the pixel size, so that it does not exceed $q$ times the box half-width. The signal-to-noise ratio is defined in the Methods.

Supplementary Table S2: **Experimental datasets.**

| | 80S ribosome (EMPIAR-10028) | Hemagglutinin (EMPIAR-10096) | 50S assembly (EMPIAR-10076) | Spliceosome (EMPIAR-10180) |
|---|---|---|---|---|
| Challenge | Baseline | Preferred orientation | Compositional heterogeneity | Conformational heterogeneity |
| Particles | 105,247 | 130,000 | 131,899 | 327,490 |
| Original box (px) | 360 | 256 | 320 | 256 |
| Original pixel size (Å) | 1.34 | 1.31 | 1.31 | 2.12 |
| Pixel size after cropping (Å) | 3.77 | 2.62 | 3.28 | 4.25 |
| Nyquist after cropping (Å) | 7.54 | 5.24 | 6.55 | 8.50 |
| Particle diameter (Å) | 410 | 200 | 320 | 450 |

All methods were run on the same particle images, Fourier-cropped to $128 \times 128$ pixels, with $K = 50$ classes. CTF parameters were taken from the deposited metadata. We set the maximum resolution of cryoSPARC and AlignPCA2D to the Nyquist frequency at the cropped pixel size to avoid additional downsampling. The particle diameter defines both the mask and the resolution of the coarse angular search in RELION-EM and RELION-VDAM, and only the resolution of the coarse angular search in HR2D and HR2D-Lloyd.

Supplementary Table S3: **Wall-clock time of the runs in the main figures, in minutes.**

| | 80S ribosome (EMPIAR-10028) | Hemagglutinin (EMPIAR-10096) | 50S assembly (EMPIAR-10076) | Spliceosome (EMPIAR-10180) |
|---|---|---|---|---|
| HR2D | 88 | 115 | 102 | 282 |
| HR2D-Lloyd | 80 | 113 | 88 | 250 |
| RELION-EM | 131 | 175 | 204 | 680 |
| RELION-VDAM | 28 | 32 | 34 | 131 |
| cryoSPARC | 6 | 6 | 6 | 10 |
| AlignPCA2D | 14 | 18 | 21 | 65 |

All runs used a single NVIDIA V100-SXM2-32GB GPU. Times are rounded to the nearest minute.
